# Deep Mutational Scans Reveal Intrinsic and Epistatic Constraints on Human CENPA

**DOI:** 10.64898/2026.12.10.772404

**Authors:** Maria Toro Moreno, Charlotte Booke, Matthew Chan, Rebecca Ferreira Alves, Jingyou Rao, Albert Xue, Heungwon Park, Harold Pimentel, Arvind R. Subramaniam, Harmit S. Malik

## Abstract

Centromere protein A (CENPA) defines the centromere and mediates chromosome segregation in every mitosis, yet it evolves rapidly. Which residues constrain its mitotic function remains unclear. We developed a high-throughput complementation assay to perform deep mutational scanning (DMS) of CENPA, measuring the mitotic fitness of every missense variant in human cells. Intolerant residues concentrated at interfaces with CENPA itself, histone H4, and the chaperone HJURP. Most other residues tolerated mutation, including those contacting CENPC and CENPN. Our DMS analysis could not reveal whether this tolerance is intrinsic or buffered by other centromeric proteins. Therefore we repeated the screen in cells lacking CENPB, a paired design we term epistatic DMS (epiDMS). Six CENPA residues became intolerant in the absence of CENPB: three at the CENPA-CENPC interface, recapitulating CENPB’s ability to recruit CENPC, and three buried at the CENPA-H4/H2A interface, revealing a previously unrecognized CENPB-dependence. epiDMS thus uncovers protein epistasis at single-residue resolution.

## Introduction

After every cell division, each daughter cell must inherit a complete copy of the genome. The centromere, a specialized chromosomal region where kinetochores form and spindle fibers attach, directs this process in mitosis and meiosis. Centromere identity is specified by CENPA, a histone H3 variant incorporated into centromeric nucleosomes in place of canonical H3 (*1*–*4*). Its sequence in turn dictates the structure of these nucleosomes (*5*–*9*) and the binding surfaces through which kinetochore proteins are recruited (*10*–*13*).

Although CENPA is conserved across most eukaryotes, it evolves more rapidly than many other essential proteins (*14*–*17*). This rapid evolution may result from centromere drive, in which centromeres compete during female meiosis in plants and animals for inclusion in the one of four meiotic products that is retained in the oocyte nucleus (*18*). Under this model, CENPA and other centromeric proteins evolve to suppress ‘selfish’ centromeres and maintain balanced chromosome segregation. Whether rapid evolution due to ‘centromere drive’ adversely affects CENPA’s mitotic functions remains unclear. The functional consequences of substitutions at some CENPA residues have been studied in detail (*19*–*23*), but these represent a small subset of all possible changes. Moreover, they have been classified in a binary fashion as either disrupting or preserving function, whereas most substitutions likely fall along a continuum of fitness consequences. Natural sequence variation alone cannot fill this gap, because differences observed across species may reflect tolerance at specific sites, lineage-specific constraints, or buffering by other centromeric proteins. Separating constrained from tolerant CENPA sites therefore requires a systematic assessment of how substitutions across the entire sequence affect its essential functions. Deep mutational scanning (DMS) does this by introducing all possible missense changes and evaluating their relative fitness consequences in a pooled assay (*24*–*26*).

However, even a comprehensive DMS fitness map describes a protein in a single genetic background. A residue that tolerates substitution may be intrinsically tolerant, or the consequences of substituting it may be masked by a partner protein. The two cases are indistinguishable in one genetic background. Telling them apart requires altering the background and asking which residues become constrained. Although this problem applies to many proteins, it is particularly acute for CENPA, which functions within a dense and partially redundant network of centromeric and kinetochore proteins (*27*). Tethering CENPT or CENPC to an ectopic, non-centromeric locus in chicken DT40 and human cells, for example, is sufficient to nucleate a functional kinetochore-like structure even without CENPA (*28*). Buffering also acts on the CENPA nucleosome itself: CENPB, a centromere-binding protein dispensable for viability in mice (*29*), supports the fidelity of chromosome segregation in part by helping recruit CENPC to centromeres independently of direct CENPA-CENPC interactions (*30*). As a result, CENPA recruitment of CENPC becomes vital when CENPB is absent or reduced (*31*). So far, identifying such epistatic interactions has relied on detailed studies that idiosyncratically analyze one residue at a time and do not readily generalize across proteins.

Here, we measured the mitotic fitness of every CENPA missense substitution in human cells, and asked how much of the resulting tolerance depends on a partner protein. First, we developed a landing-pad complementation assay that simultaneously depletes endogenous CENPA and expresses a single CENPA variant in its place, making DMS of this essential gene feasible. The resulting fitness landscape provided a continuous measure of mutational tolerance at every residue and identified putative dominant-negative variants. Mapping these constraints onto the structure of the centromeric nucleosome identified the interactions that shape CENPA sequence and mitotic function, including those with other constitutive centromere-associated network (CCAN) proteins. Second, we repeated the CENPA DMS in an isogenic CENPB-null background, a paired design we term epistatic DMS (epiDMS). epiDMS revealed two clusters of CENPA residues and two distinct roles for CENPB. One cluster lay at the CENPA-CENPC interface, recapitulating CENPB’s role in recruiting CENPC when that interaction is impaired, at single-residue resolution. The other comprised buried residues at the CENPA-H4/H2A interface, revealing a CENPB-dependence that current models of CENPA function do not predict. Our studies thus map the fitness landscape of an essential human protein and provide a general means to reveal protein epistasis at the molecular level.

## Results

### A high-throughput complementation assay to study fitness landscapes of essential genes

*CENPA* is essential for chromosome segregation. Its loss leads to rapid dilution of the CENPA protein at centromeres, followed by loss of mitotic chromosome segregation integrity and cell viability within a few cell cycles. This short window makes high-throughput complementation assays of essential genes difficult, since clonal lines lacking functional CENPA cannot be propagated. As a result, DMS of essential genes has typically relied on exogenous or ectopic expression systems that do not require complementation of the endogenous gene, which uncouples variant fitness from cell survival (*32, 33*). A second challenge is expression noise. Lentiviral transduction and piggyBac transposition place transgenes at random genomic sites, and the resulting expression differences can confound quantitative comparisons among variants (*32, 33*).

To overcome both these hurdles, we developed a complementation assay that introduces *CENPA* variants (hereafter *CENPA*^*‡*^) one at a time at the same genomic site, while also deleting the endogenous *CENPA* gene (**Figure 1a**). We used an established ‘landing pad’ in the *AAVS1* locus of 293T cells carrying a tet-inducible Cas9 and an orthogonal attB* site (*34, 35*). At this site, we introduce a construct with a tet-inducible *CENPA*^*‡*^ variant and dual guide RNAs (gRNAs) that target the endogenous *CENPA* locus but not the introduced *CENPA*^*‡*^ variant (**Figure S1a**). Doxycycline induction drives expression of Cas9, which targets the endogenous *CENPA* locus, as well as expression of the *CENPA*^*‡*^ variant that must complement the loss of endogenous *CENPA* for cells to survive (**Figure 1a**).

**Figure 1.**
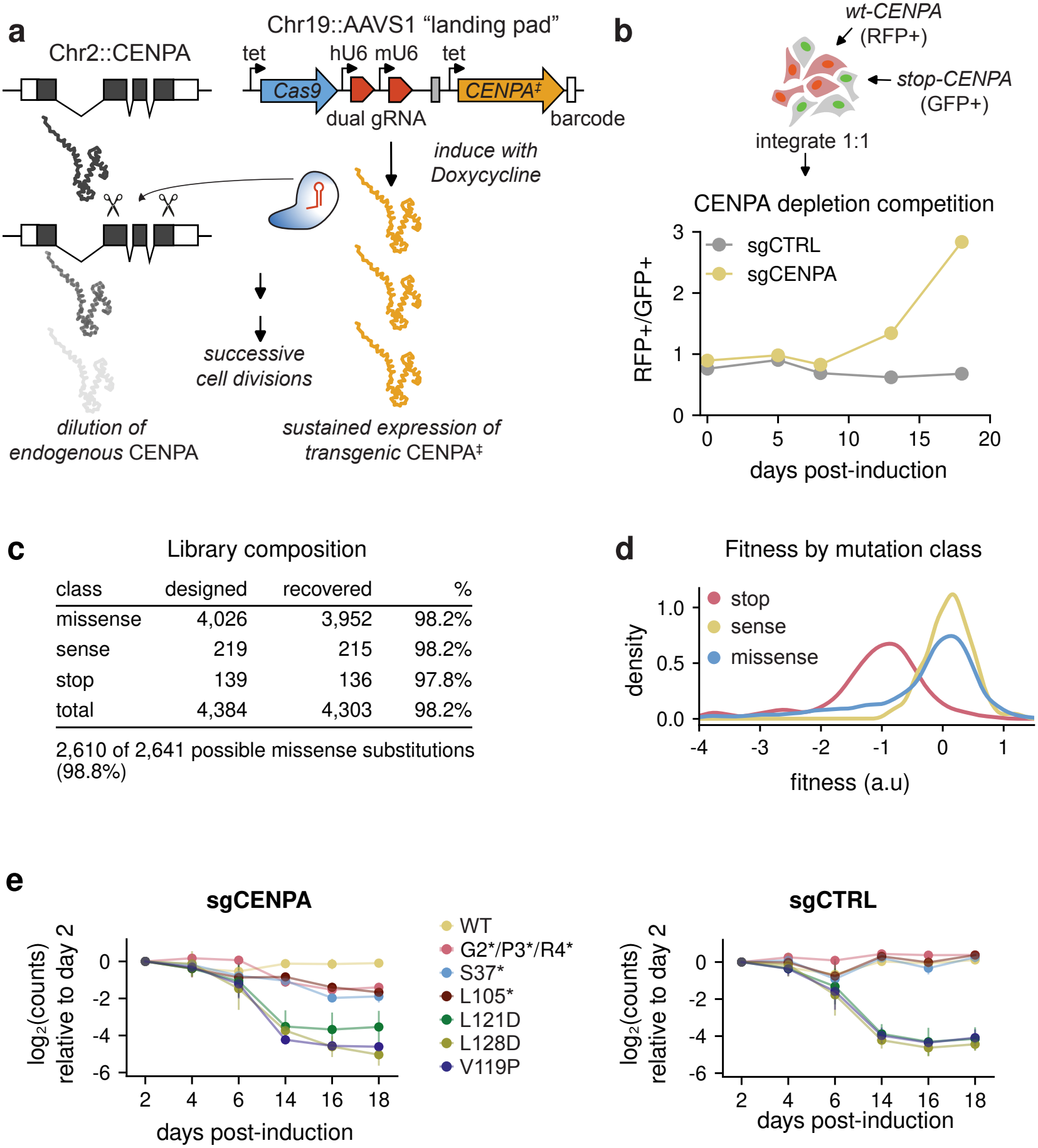
A complementation assay for testing the mutational landscape of CENPA. **a**. Strategy for targeting the endogenous *CENPA* locus and complementing with a synthetic *CENPA*^*‡*^ sequence in *trans*. **b**. Competitive fitness between cells as assessed by flow cytometry. Constructs expressing either wild-type *CENPA* or *CENPA* with a triple stop codon, and either sgRNAs against the endogenous *CENPA* locus or non-targeting (control), were integrated into 293T::Cas9 cells, selected, and induced with doxycycline, then sampled at days 0, 5, 8, 13 and 18. Plots show the ratio of %RFP+ (wild-type expressing) over %GFP+ (stop expressing) at each time point. The panel shows a representative of two biological experiments. **c**. Composition of the plasmid library by variant class, as designed in oligo pools (NNK codon set) and as recovered after cloning. **d**. Rosace fitness score distributions of stop, synonymous and missense variants. **e**. Follow-up mini-screen of the dominant-negative inserts, with sgRNAs targeting endogenous *CENPA* (left) and with non-targeting sgRNAs that leave it intact (right). Abundance is plotted as log_2_ counts relative to day 2 post-induction. Points are the mean of two biological experiments and bars show the range.

We first asked whether our assay could distinguish wild-type *CENPA*^*‡*^ from null alleles. We cloned *CENPA*-targeting or non-targeting gRNAs, together with either of two recoded *CENPA*^*‡*^ variants: a codon-optimized wild-type *CENPA*^*‡*^ variant (*wt-CENPA*^*‡*^) or a loss-of-function triple-stop *CENPA*^*‡*^ variant (G2*/P3*/R4*). We marked the two constructs with co-expressed RFP and GFP, respectively. We then introduced *wt-CENPA*^*‡*^*/RFP* and *triplestop-CENPA*^*‡*^*/GFP* at a 1:1 ratio into our landing pad cells (**Figure 1b**). After induction of Cas9 and *CENPA*^*‡*^ with continuous doxycycline treatment, we monitored the relative level of RFP- and GFP-expressing cells using flow cytometry. Compared to day 0, we found that *wt-CENPA*^*‡*^*/RFP* cells were already enriched over *triplestop-CENPA*^*‡*^*/GFP* cells by 13 days, and even more so by 18 days (**Figure 1b**). This enrichment occurred only when gRNAs targeted the endogenous CENPA locus, but not in cells expressing non-targeting gRNAs.

This pilot experiment shows that our scheme allows us to test the mitotic fitness of introduced *CENPA*^*‡*^ variants using cell survival as a surrogate for *CENPA*^*‡*^-associated mitotic fitness. Furthermore, this shows that *wt-CENPA*^*‡*^ can complement endogenous *CENPA* despite being expressed from a heterologous promoter. Our findings are consistent with previous work using CRISPR/Cas9 deletion of the endogenous *CENPA* gene, which blocks production of new CENPA protein but allows existing protein to persist for several cell cycles (*11, 36, 37*). This gradual dilution gives CENPA^‡^ time to take over CENPA function, which might be advantageous over auxin-induced degradation of CENPA-AID, which rapidly removes the protein within 60 minutes (*38*).

### Deep mutational scanning (DMS) of human CENPA

We generated a site-saturation mutagenesis library of recoded, gRNA-insensitive *CENPA*^*‡*^ variants using NNK mutagenesis (N, any nucleotide; K, G or T), which ensures representation of all 20 amino acids at each position while minimizing stop codons (**Figure 1c**). The library also includes synonymous substitutions and one premature stop codon at every position, which allows us to estimate the fitness of WT and null variants, respectively. Following established DMS designs (*39, 40*), we linked each variant to a 24-nucleotide random barcode and mapped barcode-variant pairs by paired-end deep sequencing. Fitness can then be measured by sequencing the barcode alone, which avoids the PCR errors that confound direct variant identification, and the multiple barcodes carried by each variant serve as independent replicates. We then integrated the barcoded library into our attP* cell line and selected for integration using puromycin (**Figure S1b**).

To quantify fitness of different *CENPA*^*‡*^ variants, we grew these cells in doxycycline and deep-sequenced RNA barcodes from samples collected every other day for 20 days to track variant enrichment (**Figure S1c**). We sequenced RNA rather than DNA barcodes because it is a more sensitive readout of fitness since each cell contains thousands of RNA molecules, versus single-copy genomic DNA (*35*). We analyzed barcode counts with Rosace, a Bayesian framework for multi-timepoint growth-based DMS that shares information across positions to stabilize estimates, normalizing to synonymous substitutions (*41*). For each variant, Rosace returns a fitness score, negative for deleterious and positive for beneficial effects on growth, together with a local false sign rate (lfsr), the probability that the direction of the effect is misassigned. We treated variants with lfsr > 0.05 as effectively neutral, and those with lfsr ≤ 0.05 as deleterious or beneficial according to the sign of their score.

Several broad features of the DMS data were consistent with prior expectations. Variants with premature stop codons had lower fitness scores than synonymous variants (**Figure 1d**). Missense variants mostly had small fitness effects, except for a long tail of strongly deleterious variants: 44.4% were neutral, 22.5% modestly improved, and 33.1% significantly decreased in fitness. Therefore, although CENPA is essential, a large fraction of its missense variants supports short-term mitotic function.

To assess the reliability of our estimates from the initial pooled screen of *CENPA*^*‡*^ variants, we selected 22 single-missense *CENPA*^*‡*^ variants spanning DMS scores from −6.2 (strongly deleterious) to +0.6 (mildly advantageous), together with *wt-CENPA*^*‡*^ as a positive control and the *triplestop-CENPA*^*‡*^ variant as a negative control. We barcoded and integrated this smaller library into landing pad sites in 293T cells and passaged them for 18 days after doxycycline induction, harvesting RNA at days 2 and 18 for barcode counting, as before. As a fitness proxy, we calculated the (log_2_)fold-change in abundance between day 18 and day 2. We found that the fitness estimates from the two screens were strongly correlated (Pearson *r* = 0.85, *P* = 1.1×10^−7^; **Figure S1d**).

Our original pooled DMS screen found nineteen missense variants that were more deleterious than all but the most severe CENPA truncations, suggesting they are not just simple null alleles (**Figure S2**; see Methods). Our validation pooled screen retested two of them (V119P and L121D) together with L128D, which fell just short of our dominant-negative threshold. We confirmed that all three missense variants were more deleterious than *triplestop-CENPA*^*‡*^ and two other *CENPA*^*‡*^ truncation variants (S37* and L105*) (**Figure 1e**). This led us to hypothesize that these three missense variants may act as dominant-negative rather than null variants, *i.e*., they reduce fitness even when endogenous CENPA is present. To test this hypothesis, we repeated the assay with non-targeting gRNAs that leave the endogenous *CENPA* locus intact (**Figure 1e**). As expected, all three truncation *CENPA*^*‡*^ variants were neutral in the presence of endogenous *CENPA*. In contrast, V119P, L121D, and L128D were depleted by roughly an order of magnitude. Together, these results identify dominant-negative alleles of CENPA and show that our fitness estimates are reproducible across independent assays. They also illustrate the modularity of our design, in which any gene variant can be easily paired with any gRNAs to investigate distinct phenotypes.

### Mitotic constraint concentrates on CENPA’s ancient histone fold

Our DMS analyses yielded a fine-scale map of the fitness consequences of every missense variant at each residue of the human CENPA protein (**Figure 2a**). Because all variants were assayed in one pool, the map gives the relative short-term mitotic fitness of every single change at each residue. Mutational tolerance varies widely across CENPA. To summarize the overall mutational tolerance (φ) per position, we used the Rosace position-level effect, a posterior mean estimated from all missense variants at that position and normalized to the fitness of all synonymous variants. Based on this measure, mutational tolerance (φ) for missense changes ranged from near zero, where most changes are benign, to −3.7, where most changes are deleterious (**Figure 2b**).

**Figure 2.**
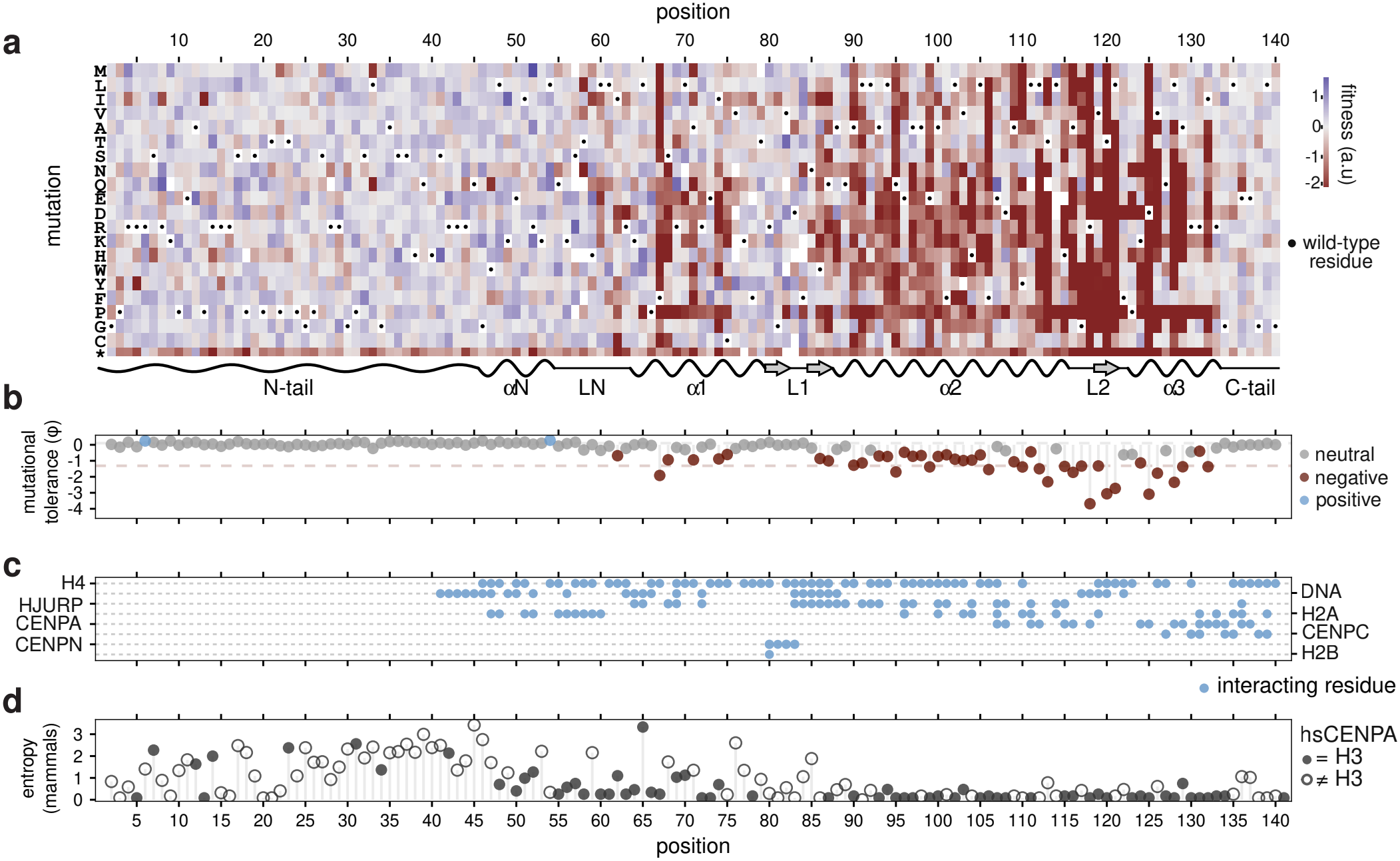
A sequence–function map of human CENPA in mitosis. **a**. Heatmap of Rosace fitness scores of all variants tested. Empty cells were not tested, and dots indicate the wild-type residue. The color scale saturates at −2. The schematic below shows CENPA secondary structure. An interactive version of these data is available at: https://malik-lab-fredhutch.github.io/dms-cenpa-2026 **b**. Mutational tolerance (φ) at each position, colored by Rosace classification as neutral, negative or positive. **c**. CENPA positions at the interface with each partner (H4, HJURP, CENPA itself across the nucleosome dyad, CENPN, DNA, H2A, CENPC, H2B), from PDBe-KB annotations for UniProt P49450. **d**. Shannon entropy per position across an alignment of 93 placental mammal CENPA sequences, spanning ~100 million years of evolution and redundancy-reduced at 90% identity. Filled circles indicate positions where the human CENPA residue is identical to human H3, open circles where it differs.

CENPA consists of an intrinsically disordered N-terminal tail and a structured histone fold domain that shares the core architecture of canonical histone H3, featuring four α-helices (αN, α1, α2, and α3) and three loops (LN, L1, and L2), which together facilitate heterodimerization with histone H4 for nucleosome assembly (**Figure 2a**) (*5*). The unstructured N-terminal tail contains several post-translationally modified residues, including G2, S7, S17, and S19; one or two missense variants at these positions were previously investigated for their mitotic consequences (*42*–*44*). At each position, we found that only a few variants were mildly detrimental. At S7, for example, only S7H, S7K, and S7T reduce fitness. Averaged across the N-tail, therefore, φ is close to zero, suggesting that the N-tail tolerated most missense changes without cost to cellular fitness (**Figure 2a-b**). Our findings are consistent with previous studies showing that even the complete deletion of the CENPA N-tail is not lethal in tissue culture cells (*30*).

Most missense mutations in the αN helix and loop LN were also tolerated, except I62 in loop LN, which tolerates no substitution to a charged residue. More unexpectedly, most of loop L1 and the C-terminal tail are similarly tolerant (**Figure 2a**). L1 forms part of the centromere-targeting domain (CATD) (*5*), and several of its residues make direct contacts with its chaperone, HJURP, and the essential kinetochore protein, CENPN (**Figure 2c**); mutations and swaps between CENPA and H3 impair these interactions and reduce mitotic fitness (*20*). Single substitutions at most L1 residues do not impair CENPA enough to cost short-term fitness. Notable exceptions are W86 and Q87, which contact H4, DNA, and HJURP and are highly intolerant (**Figures 2a-d**). Similarly, although CENPA’s C-terminal tail is required for recruiting CENPC, it tolerates single missense substitutions without cost to short-term mitotic fitness. Elsewhere in the histone fold domain (HFD), highly mutationally tolerant residues (φ ~ 0) sit side-by-side with highly intolerant residues (φ *≲* −1). For example, F67, S68, A71, and I74 are intolerant residues interspersed among mostly tolerant residues in the α1 helix. The spacing of these intolerant residues suggests that one face of the α1 helix might be especially constrained for mitotic function.

The α2 helix, the L2 loop, and the α3 helix are the most mutationally intolerant segments of CENPA: most sites in these segments tolerate no substitutions, or only highly conservative ones (**Figure 2a-b**). The α2 helix is part of the CATD, recruits HJURP, and stabilizes CENPA nucleosomes through replication and cell division. Here, 22 of 28 positions are moderately or highly intolerant, in sharp contrast to the adjoining L1 loop. The L2 loop is the single most mutationally intolerant segment of CENPA: every position is intolerant. L2, together with the N-terminal residues of the α3 helix, forms the histone-histone contacts required for nucleosome assembly. The α3 helix is likewise broadly intolerant; several of its N-terminal residues (D125, V126, and L128) are among the most intolerant in the entire protein, with φ well below −1. The six most mutationally intolerant sites in CENPA are R118, T120, and L121 in L2, and D125, V126, and L128 in the α3 helix. The dominant-negative variants described previously also fall at several of these same positions (**Figure S2a**). Mutational intolerance in CENPA is therefore concentrated in residues that help build and stabilize the centromeric nucleosome.

### Deep mutagenesis distinguishes recognition from overall constraint

We compared CENPA mutational constraint with evolutionary conservation, measured by entropy, over ~100 million years of CENPA evolution in placental mammals (*45*) (**Figure 2d**). Most positions in the CENPA HFD with low entropy (more conserved) are also highly intolerant of missense substitutions. However, many CENPA residues that remained invariant in placental mammal evolution were nonetheless mutationally tolerant in our assay. For example, multiple residues in the N-terminal tail are nearly invariant across placental mammals (**Figure 2d**) yet tolerate almost any substitution in the DMS analysis (**Figure 2a-b**). We also found evolutionarily conserved but mutationally tolerant residues in the LN and L1 loops and the α1 helix. Conservation at these positions may therefore reflect selection acting outside somatic mitosis, which our assay does not measure: meiotic segregation, germline inheritance, or mitotic functions over longer timescales.

Mutational tolerance may also reflect evolutionary constraints at much shorter timescales. We found that missense variants recorded in the human population (gnomAD) and in cancer genomes (PanCancer Atlas) are rare (**Figure S3a-b**) and skew toward the neutral variants in our map (**Figure S3c**). The mutation burden in **Figure S3b** accounts for coding length but not for mutational opportunity or expression, so it is consistent with purifying selection against the deleterious variants identified here without establishing it.

Low conservation among placental mammal CENPA orthologs also largely correlates with divergence between human CENPA and H3 histone fold domains (HFDs) (**Figure 2d**). We compared our DMS results with previous alanine scans of yeast H3 (*46*) and yeast CENPA^Cse4^ (*47*) at equivalent residues. Of the 44 residues identical in human CENPA, human H3, yeast H3, and CENPA^Cse4^, eight were essential in one or both scans, and six of these are also significantly intolerant in our assay (H115, R118, T120, D125, L128, and E99; **Figure 2d, Table S1**). The exceptions, I51 and Q55, are essential in yeast H3 but tolerant in human CENPA. Twelve further ultraconserved residues, most strongly F67 and Q95, are significantly deleterious when mutated in our assay, although an alanine substitution at the equivalent yeast residue is viable. Thus, the most mutationally constrained residues of the histone fold are shared from yeast to human.

Discriminating between CENPA and H3 is a key function of the HJURP chaperone and other CENPA-interacting inner kinetochore proteins (*23, 48, 49*). Thus, we predicted that substituting an H3 residue at a CENPA position that distinguishes the two should compromise discrimination and reduce mitotic fitness. We compared the fitness consequences of all missense mutations at CENPA residues that differ from H3. Of the 37 residues that differ between CENPA and H3 in the HFD, seven (S68, V76, N85, L91, H104, A109, L135) were significantly deleterious when mutated to the H3 residue (**Figure S4a**). Of these, four are buried in the CENPA nucleosome and broadly intolerant, so we cannot attribute their intolerance to H3 residues specifically: L91, H104, and A109 reject nearly all substitutions, and S68 rejects several charged residues. In contrast, we see a clear signature of H3 residue avoidance for solvent-exposed V76, N85, and L135, which tolerate nearly every substitution except H3-like residues (**Figure S4a**). V76 prevents the H4 N-terminal tail from adopting its H3 conformation and licensing H4K20 monomethylation (*50*); N85 contacts H4 and HJURP and is necessary but not sufficient for HJURP binding and centromeric CENPA loading (*23*) (**Figure S4b-c**); and L135 contacts CENPC, which reads the CENPA C-terminal region by hydrophobicity rather than sequence (*51*) (**Figure S4c**). While no single residue is sufficient to confer recognition (*23*), each of these three residues is individually necessary for CENPA versus H3 discrimination. These results parallel previous findings in which surface-exposed CATD residues are the primary sequence determinants of HJURP recognition, whereas buried residues instead confer rigidity on the CENPA-H4 interface and are required for efficient centromeric incorporation (*23*). Our data extend this distinction to individual residues: V76, N85, and L135 are tolerant of every missense substitution except the one that would make CENPA look like H3.

### Nucleosome assembly, not kinetochore attachment, constrains CENPA

To assess structural constraints on CENPA, we compared variant fitness with solvent accessibility in the assembled nucleosome and with predicted stability changes of the CENPA-H4 heterodimer with ΔΔG predictions from ThermoMPNN (*52*) using structures of the CENPA nucleosome (*53*) and the CENPA-H4-HJURP complex (*54*). We found that mutations at buried positions were more deleterious than those at exposed sites (median fitness −0.68 vs −0.01; Wilcoxon *P* = 7.3×10^−44^; Spearman ρ = 0.38; **Figure S5a**), and predicted destabilization correlated with fitness (ρ = −0.39; **Figure S5b**). However, only about half of deleterious variants were predicted to destabilize the heterodimer (ΔΔG > 1.0 kcal/mol). Protein stability therefore explains only part of the mutational constraint on CENPA, consistent with previous studies showing that conservation of histone H3 cannot be explained by stability alone (*55*).

We next asked which of CENPA’s interactions best explain its pattern of constraint. CENPA contacts H4, H2A, H2B, centromeric DNA, the chaperone HJURP, the kinetochore proteins CENPC and CENPN, as well as a second copy of itself across the nucleosome dyad (*5, 51, 56, 57*) (**Figure 2c**). We mapped the DMS mutational tolerance (φ) (**Figure 2b**) onto available CENPA structures (**Figure 3b-d**). Across these eight interfaces, the homotypic interface CENPA makes with its own second copy across the nucleosome dyad was the most constrained. R118, D125, and L128, among the intolerant H3-identical residues described above, interdigitate into the four-helix bundle that tetramerizes two CENPA/H4 dimers (*6*), as they do in the canonical nucleosome (*57*). Of the 17 CENPA residues at this interface, 11 are significantly deleterious when mutated (median φ = −1.13, against −0.35 at the next most constrained interface, HJURP; **Figure 3a**). This interface is also the most enriched for dominant-negative variants: 5 of its 17 residues have at least one dominant-negative missense variant, versus 6 of the 62 CENPA residues that contact H4 (**Figure 3b, Figure S2a**).

**Figure 3.**
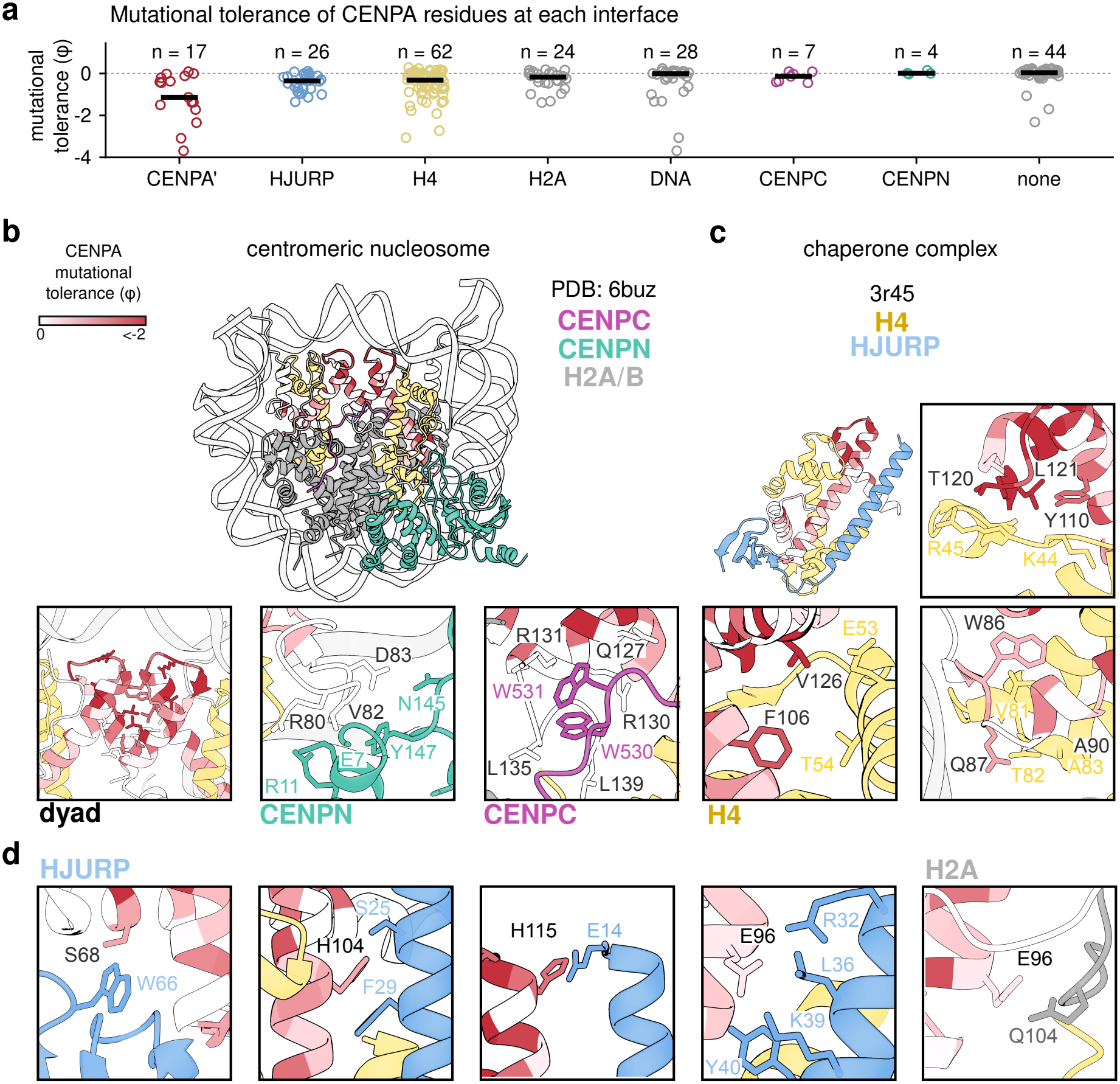
CENPA constraint concentrates at the nucleosome assembly interfaces. **a**. Mutational tolerance (φ) of CENPA residues at each annotated interface and at no annotated interface. Each circle is one residue, bars mark medians, and n is the number of scored residues. Circle colors match the partner chains in **b**–**d**; CENPA is red, and DNA, H2A and residues at no interface are gray. Interfaces are PDBe-KB annotations for UniProt P49450. **b**. CENPA nucleosome (PDB 6buz) with CENPA residues colored by φ (white to red, saturating at −2). Zooms show, left to right: the CENPA–CENPA four-helix bundle across the dyad, the CENPA–CENPN interface, the CENPA–CENPC interface. **c**. CENPA–H4–HJURP complex (PDB 3r45) colored by φ, with zooms of the CENPA–H4 interface and the interacting residues from both chains. **d**. The CENPA–HJURP interface in the same complex, drawn as in **c**. The rightmost view shows E96 in the nucleosome (PDB 6buz), where it contacts H2A Q104. CENPA residues are labeled in black and partner residues in the color of their chain.

CENPA contacts H4 across its entire histone fold domain, and this interface is broadly constrained: 25 of its 62 residues are significantly deleterious when mutated, compared with 3 of the 44 CENPA residues at no annotated interface (**Figure 3a-c**). The most constrained include Y110, T120, and L121, which anchor H4 K44 and R45; V126, which contacts H4 E53; F106, which packs into a hydrophobic pocket; and Q87 and A90, which pack against the H4 α2 helix. CENPA’s interface with its chaperone, HJURP, is similarly constrained, with 12 of its 26 residues being significantly intolerant of missense changes (**Figure 3a, 3d**). By contrast, the centromere-specific interfaces are broadly tolerant: only 1 of the 7 CENPC-contacting residues and none of the 4 CENPN-contacting residues are significantly intolerant of missense mutations (**Figure 3a-b**). L135 and L139 both contact CENPC W530, yet only substitutions that introduce charge are deleterious (L135D, L135E, L139K, and L139D, with L139C the one exception; **Figure 3b**); these results echo previous findings that CENPC distinguishes the CENPA tail from the H3 tail using hydrophobicity rather than sequence (*51*). Although R80 and G81 are required for CENPN to discriminate CENPA from H3 nucleosomes (*58*), both positions individually tolerate nearly all missense substitutions in our assay (**Figure 3b**).

CENPA’s tolerance at the CENPC and CENPN interfaces thus contrasts sharply with the stringent constraint at nucleosome assembly interfaces. Redundancy within the centromeric protein network could explain this difference. CENPN and CENPC stabilize CENPA nucleosomes alone or additively in vitro, yet removing both from cells, or mutating CENPA so that it binds neither, leaves centromeric CENPA stability intact (*59*). If redundancy is what makes these interfaces appear tolerant, this tolerance should vanish when a buffering partner is removed.

### epiDMS reveals focal buffering of CENPA missense variants by CENPB

CENPA residues are tolerant of single missense mutations, including at CENPC and CENPN interfaces, suggesting that the centromeric protein network harbors considerable functional redundancy (**Figure 4a, Figure S6a**) (*37*). If functional redundancy buffers the fitness effects of mutations at specific CENPA residues, removing it could unmask affected CENPA residues and even potential buffering mechanisms. Removing other centromeric/kinetochore proteins is non-trivial, since most centromeric proteins, like CENPA, are essential. CENPB is a notable exception: CENPB-null mice are viable with no obvious mitotic defects (*60, 61*). In human cells, CENPB forms stable complexes with CENPA nucleosomes (*62*), helps recruit CENPC to centromeres, and augments chromosome stability (*30*). We hypothesized that differences between paired DMS analyses on CENPA with or without CENPB (epiDMS, or epistatic DMS) could highlight CENPA residues that become more intolerant upon CENPB loss, revealing potential mechanisms by which CENPB buffers CENPA function.

**Figure 4.**
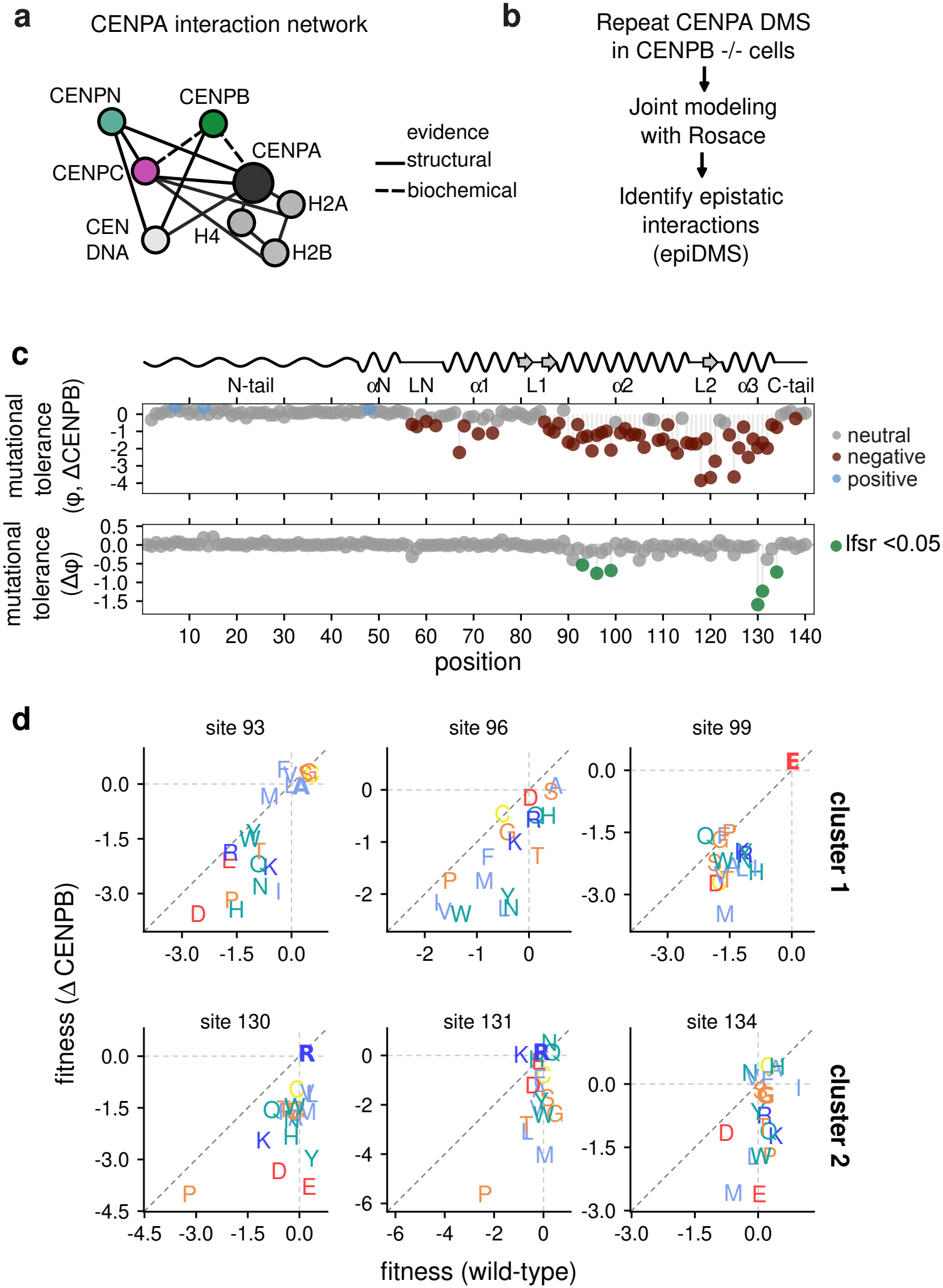
epiDMS screen to identify CENPB-dependent constraints. **a**. CENPA-centered interaction network. Solid lines mark interactions supported by structural evidence and dashed lines those supported by biochemical evidence from the literature. Key references for each edge are listed in **Figure S6a. b**. Experimental design for epistatic DMS (epiDMS): the same deep mutational scan of CENPA run in wild-type and CENPB-knockout cells. **c**. Site-level mutational tolerance (φ) in the CENPB-knockout background, colored by Rosace classification as neutral, negative or positive, above the change in tolerance between backgrounds (Δφ, knockout minus wild type). The schematic above shows CENPA secondary structure. Positions with lfsr < 0.05 are highlighted in green. **d**. Fitness of individual variants in the wild-type against the CENPB-knockout background, at the six positions with a significant negative Δφ: cluster 1, A93, E96 and E99 in the α2 helix, above cluster 2, R130, R131 and G134 in the C-terminal tail. Each letter is the residue at that position, colored by its Clustal amino acid property, with the wild-type residue in bold at the score of its synonymous variant.

To perform epiDMS analyses, we generated CENPB knockout cells (Δ*CENPB*) in our 293T background (**Figure S7**) and repeated the CENPA DMS using the same approach outlined previously (**Figure 4b**). We recovered a detailed fitness map of nearly all CENPA missense variants at every residue in the absence of CENPB (**Figure S8**). We found that loss of CENPB sensitized cells to reduced CENPA function: the median fitness of variants carrying premature stop codons fell from −1.03 to −1.70 (**Figure S8a**). In contrast to premature truncation mutants, the missense landscape barely changed (from −0.067 to −0.015 without CENPB) (**Figure S8a**). Heightened sensitivity to CENPA loss with an unchanged missense landscape suggests that CENPB buffers specific interaction interfaces and not CENPA as a whole.

To identify residues with altered constraints, we first used Rosace to compute CENPA’s mutational tolerance (φ) per position in Δ*CENPB* cells (**Figure 4c**). We then extended Rosace analyses to infer epistasis between genetic backgrounds at both the variant and position level. For each variant, we modeled the difference in fitness score between the Δ*CENPB* and wild-type backgrounds as drawn from a normal distribution with a position-level mean and variance. The position-level mean (Δφ) summarizes the evidence for epistasis across all mutations at every CENPA residue (**Figure 4c**); we called these differences significant at a local false sign rate (lfsr) below 0.05. Under this convention, a negative Δφ indicates that mutations at a position are significantly more deleterious in the absence of CENPB.

We found that most CENPA residues had similar fitness scores across both Δ*CENPB* and wild-type backgrounds: only six CENPA residues became more constrained in the absence of CENPB with a significant negative Δφ (**Figure 4c**). These six residues fall into two clusters, which suggests two mechanisms of CENPB-mediated epistasis or buffering. The first cluster consists of three residues in the α2 helix (A93, E96, E99) that were already mildly deleterious in wild-type cells and became significantly more so in Δ*CENPB* cells (**Figures 4c-d**). Cluster 1 residues are buried within the CENPA nucleosome; all three residues (A93, E96, E99) contact histone H4, and E96 additionally contacts H2A of the opposite histone fold across the nucleosome dyad (**Figure 2c, Figure S6b**). We hypothesize that mutations at these cluster 1 sites might destabilize the CENPA nucleosome and lower mitotic fitness, whereas CENPB might compensate for this instability in trans by stabilizing or retaining weakened nucleosomes.

### CENPB masks deleterious effects of CENPA mutations at the CENPA-CENPC interface

The second cluster included three residues in the C-terminal tail (R130, R131, G134), which were highly mutationally tolerant in the presence of CENPB but highly intolerant in its absence (**Figures 4c-d**). These residues (R130, R131, and G134) are surface-exposed at CENPA’s binding interface with CENPC (**Figure 5a**). Although their mutational tolerance may seem unexpected given their direct role in CENPC recognition, previous studies showed that CENPB maintains a fraction of centromeric CENPC through a CENPA-independent pathway (*30, 31*). CENPB-dependent recruitment of CENPC could compensate for weakened CENPA-CENPC binding in cells encoding CENPA with cluster 2 mutations. However, in Δ*CENPB* cells, the same CENPC-recruiting mutations would severely compromise fitness. Thus, the requirement for R130 and R131 (and possibly G134) could only become apparent in the absence of CENPB. We focused on R130 and R131, which showed the strongest epistatic signal, for follow-up validation.

**Figure 5.**
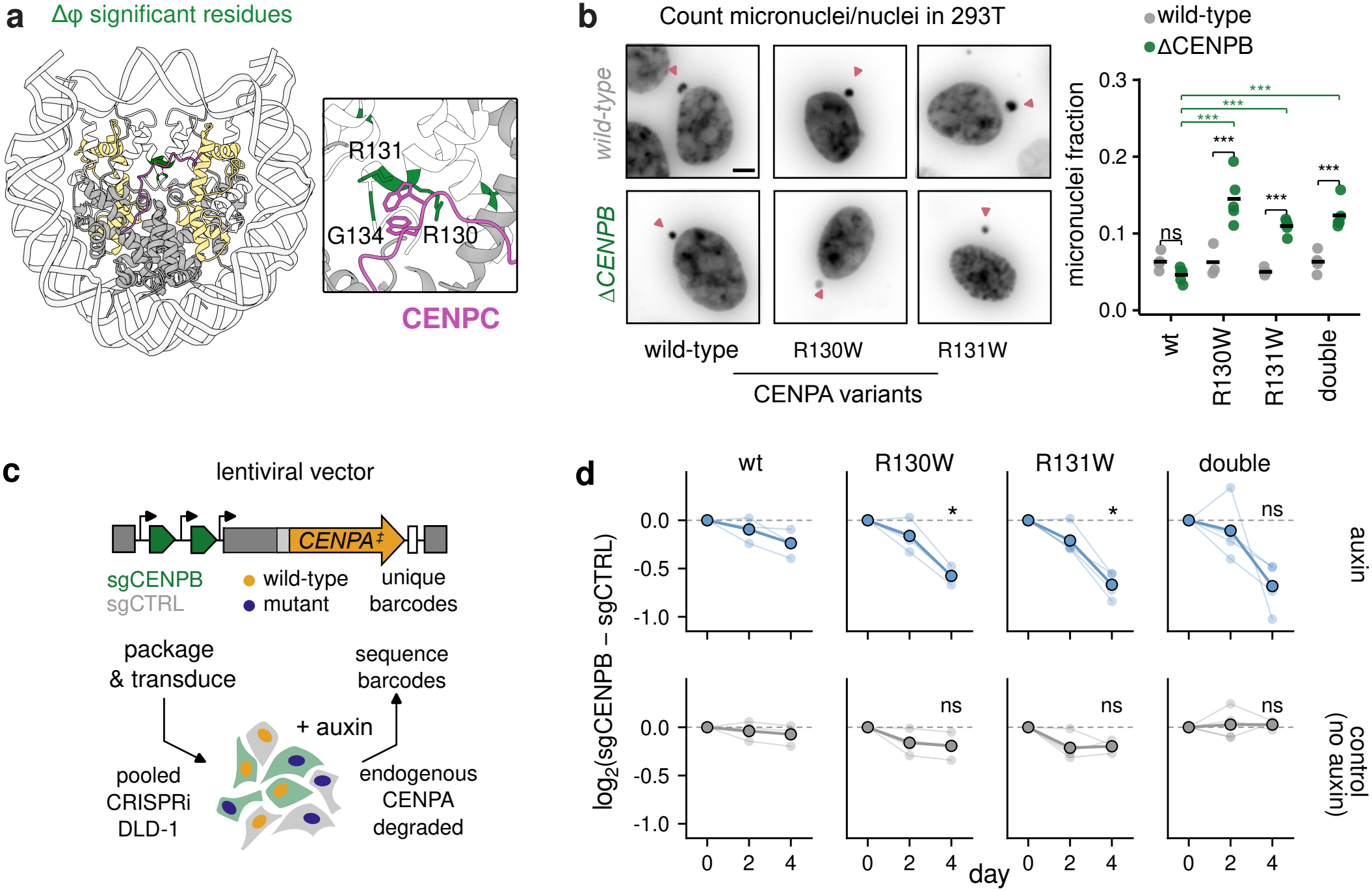
CENPB buffers constraints at the CENPA–CENPC interface. **a**. CENPA nucleosome bound by CENPC (PDB 7pii), with CENPA colored by Δφ and positions with a significant Δφ in green, as in **Figure 4c**, and CENPC in magenta. The zoom shows the cluster 2 residues R130, R131 and G134 against the CENPC central region. **b**. Micronuclei in 293T cells expressing wild-type or mutant *CENPA*^*‡*^ in the wild-type or Δ*CENPB* background. Left, examples of micronuclei from each condition, DAPI, contrast inverted, with an arrowhead on the micronucleus; columns are the *CENPA*^*‡*^ variant and rows the background. Scale bar, 5 µm. Right, the fraction of nuclei with micronuclei per well for each cell line, with the mean drawn; double is the R130W/R131W variant. Black brackets compare the Δ*CENPB* background with wild type for one variant; green brackets compare each variant with wild-type *CENPA*^*‡*^ within the Δ*CENPB* background. Tukey HSD on the per-well fractions. StarDist segmented and counted the nuclei; micronuclei were manually counted in Fiji. **c**. Pooled competition assay in DLD-1 cells. Above, the lentiviral construct, which pairs a dual-sgRNA cassette, non-targeting (sgCTRL) or *CENPB*-targeting (sgCENPB), with one *CENPA*^*‡*^ variant and a unique barcode. The transduced populations are pooled; one endogenous *CENPA* allele carries an auxin-inducible degron and the other is nonfunctional, so auxin leaves the cells dependent on the transduced variant, and the barcodes are then sequenced. Cell body color marks the guide and nucleus color marks wild-type or mutant *CENPA*^*‡*^. **d**. CENPB dependence of fitness by day, with auxin (above, blue) and without auxin (below, gray): log_2_ fold change for the CENPB-targeting guide minus the non-targeting guide, each relative to its own replicate’s day-0 baseline, so that day 0 is zero by definition. Thin lines are the individual biological replicates and the thick line is their mean. Each mutant is compared with wild-type CENPA in CENPB dependence at day 4 by paired *t* test (per-replicate differences, Holm-corrected over the three mutants). Adjusted *P* with auxin: 0.023 (*) for R130W and R131W and 0.095 for the double mutant; without auxin, adjusted *P* = 0.25 for all three.

To test this, we used two orthogonal approaches. First, we introduced HA-tagged *CENPA*^*‡*^ variants carrying R130W, R131W, or the R130W/R131W double substitution in the landing pad in wild-type and Δ*CENPB* 293T cells. Ten days after inducing knockout of endogenous CENPA via CRISPR/Cas9 (mimicking the DMS screen), we scored micronuclei formation, a marker of chromosomal instability (**Figure 5b**). In wild-type cells encoding CENPB, we found that R130W, R131W, and R130W/R131W variants formed micronuclei at similar rates to wild-type *CENPA*^*‡*^ (Tukey HSD, adjusted *P* > 0.9 for all three). However, in the Δ*CENPB* background, the same variants formed micronuclei at two to three times the rate of wild-type *CENPA*^*‡*^ (3.1-, 2.4-, and 2.7-fold, respectively; adjusted *P* < 10^−4^), and each formed significantly more micronuclei than its counterpart in wild-type cells (**Figure 5b**), confirming that the R130 and R131 variants’ defect in chromosome segregation depends on CENPB, at least in 293T cells.

Second, we investigated whether the CENPB-dependent fitness effects of these variants extended to other cell lines. For this, we used pooled competition assays in DLD-1 cells, in which one endogenous *CENPA* allele carries an auxin-degron tag, and the other is rendered nonfunctional by destabilizing mutations (*11, 22*) (**Figure 5c**). Using dCas9-based CRISPRi, we could also efficiently knock down CENPB in these cells using a targeting sgRNA (**Figure S7d**). We transduced these DLD-1 cells with barcoded lentiviral constructs pairing different CENPA variants (wild-type, R130W, R131W, or R130W/R131W) with either a non-targeting (CTRL) or CENPB-targeting sgRNA (**Figure 5c**). We sorted each transduced population for low reporter expression to select for low-copy integrants. Next, we treated the cells with auxin, degrading endogenous CENPA-AID and making cells dependent solely on the transduced CENPA variant. As a control, we withheld auxin treatment, leaving endogenous CENPA intact. We tracked barcode frequencies in both cases using deep amplicon sequencing on days 0, 2, and 4 across four biological replicates. For each variant, we defined the CENPB dependence of fitness as log_2_(CENPB fold-change) − log_2_(CTRL fold-change), relative to each replicate’s own day-0 baseline.

Upon auxin treatment (which induces the rapid loss of endogenous CENPA protein), cells encoding either single mutant (R130W, R131W) were significantly depleted relative to those encoding wild-type CENPA specifically in the CENPB-knockdown background (−0.34 and −0.43 log_2_; paired *t*-test, Holm-corrected *P* = 0.023 for both mutants) (**Figure 5d**, top row). We observed a similar depletion for the R130W/R131W mutant (−0.44 log_2_), but not at significant levels (*P* = 0.095, *n* = 4). In contrast, in the absence of auxin treatment (when cells express endogenous CENPA), we found that loss of CENPB had no significant effects on the fitness of cells carrying any of the four CENPA variants (**Figure 5d**, bottom row). Although the R130W and R131W variants had mild impairment, these were not significant. Moreover, the double R130W/R131W variant had no visible fitness difference.

Overall, using two cell types and two orthogonal assays, our results demonstrate CENPB-dependent fitness costs for R130 and R131 variants, consistent with CENPC-mediated buffering. Without CENPB, mutations at the CENPA-CENPC interface that were previously tolerated become deleterious. CENPB-dependent CENPC recruitment was already shown (*30*). Our epiDMS analyses localize it to three specific residues and assign each a quantitative effect size. Paired epiDMS thus recovers the known cluster 2 mechanism and reveals a candidate new one at cluster 1.

## Discussion

DMS analyses provide a powerful means to describe the fitness landscape of any protein using pooled assays. Here, we devised a simultaneous depletion and complementation assay to generate a comprehensive, residue-resolved fitness map of human CENPA, which is essential for mitosis in human cells and in most eukaryotes. This scheme is a broadly applicable framework for mapping fitness landscapes of essential genes: it overcomes prior difficulties in assessing variant function when cell survival strictly depends on that variant. By decoupling variant integration from expression-level noise using the previously demonstrated ‘landing pad’ approach (*34, 35*), we obtain fitness estimates that more directly reflect each variant’s functional consequences. This approach should generalize to other essential genes without requiring extensive cell-line re-engineering.

Our design has caveats. First, we measure CENPA variant fitness in an immortalized 293T cell line; the CENPA fitness landscape may differ in other cells. Second, because the complementing *CENPA* transgene is expressed from a heterologous promoter, transgenic *CENPA*^*‡*^ is not necessarily expressed at wild-type levels. Prime editing at the endogenous *CENPA* locus could test variants without ectopic integration or overexpression (*63*), but its current heterogeneous efficiencies bias variant and allele representation. Nevertheless, future studies of essential genes are likely to use both complementation and endogenous-locus editing. Third, we assay single missense substitutions, which may not abrogate an interaction that multiple substitutions or domain swaps can disrupt.

So, mutational tolerance at a single residue in our assay does not establish that the position is functionally dispensable. Finally, our assay reports on maintaining centromere function in mitosis, rather than in meiosis or establishing centromeres *de novo*, each of which may impose distinct constraints (*21,64*).

Prior work suggested that mitotic function is the principal source of sequence constraint at CENPA (*30, 65*). Our results qualify that view: within mitosis, the intolerant positions are the ones that build the centromeric nucleosome, at the interfaces with histone H4, with HJURP and with CENPA itself. Most other positions tolerate missense substitutions, including CCAN-facing surfaces and residues invariant across placental mammals in the N-terminal tail, the LN and L1 loops and the α1 helix. We suggest that conservation at these positions reflects selection beyond somatic mitosis: meiotic segregation fidelity, inheritance of centromere identity through the germline, or early embryonic divisions. Testing specific CENPA variants *in vivo*, for instance in mouse strains, would separate meiotic from mitotic constraint.

Our DMS analyses reveal one type of constraint that may not be so readily deduced from evolutionary conservation. We found that three residues differing between CENPA and H3 (V76, N85, and L135) tolerate nearly every substitution except the one that would restore the H3 residue. These positions are not conserved in the usual sense, yet substitutions toward the H3 residue are deleterious. Together they suggest that several residues across the protein, each individually necessary, maintain CENPA identity by guarding a different partner interaction against H3 mimicry. Since these positions vary freely in every direction but one, these constraints would be missed by any analysis that scores residues only based on evolutionary conservation or divergence.

An alternative explanation for the unusually high tolerance we observe at many CENPA residues is that deleterious consequences are masked by buffering from other centromeric proteins. Indeed, our epiDMS analyses of CENPA in a CENPB-null background specifically highlighted six residues out of the full protein that showed significant epistasis with CENPB loss. Thus, CENPB buffering is focal rather than global, implying that redundancy in the centromere network is limited to specific interfaces rather than a diffuse property of the system.

The six CENPA residues identified by the CENPB epiDMS analyses fall into two clusters that implicate CENPB in two distinct roles. One of these, cluster 2 (R130, R131, G134), lies at the previously mapped CENPA-CENPC interface (*51, 53*), consistent with previous findings that CENPB-mediated CENPC recruitment can substitute for direct CENPA-CENPC contacts (*30, 31*). A previous study ablated the CENPA-CENPC interaction, making CENPC recruitment entirely CENPB-dependent, yet it still supported segregation of all chromosomes except the Y, which lacks centromeric CENPB-binding sites (*30, 31*). Our epiDMS analyses recover this dependency, showing that the method detects a known conditional interaction at single-residue resolution. This comparison also complements the previous study, which inferred CENPB dependence by contrasting the naturally CENPB-box-deficient Y chromosome with CENPB-bound autosomes within the same cells (*30, 31*). Because we compare otherwise isogenic cell lines within a single autosomal background, we can more unambiguously attribute fitness differences among CENPA variants to the presence or absence of CENPB.

Our epiDMS analyses also reveal previously unidentified CENPB buffering of CENPA mutations in cluster 1 residues (A93, E96, E99), which lie at CENPA’s interface with histone H4 and, for E96, with H2A within the nucleosome core. The cancer-associated H3.1 E97K mutation, corresponding to E99 in human CENPA, has been shown to destabilize H3.1 nucleosomes (*66*). We hypothesize that the cluster 1 residues we have identified similarly destabilize CENPA nucleosomes, which CENPB may stabilize directly, through effects on nucleosome structure or positioning. This possibility is consistent with prior work showing that CENPB binding at the B-box can alter nucleosome positioning on α-satellite DNA in vitro (*67*) and that CENPA depletion increases CENPB mobility at centromeres in cells (*68*). Alternatively, CENPB’s buffering of deleterious consequences at cluster 1 residues may be indirect, mediated by CENPB-dependent CENPC recruitment and the stabilizing influence of other CCAN proteins. Further work is needed to understand the mechanism behind this CENPB dependency.

Natural sequence conservation reflects selection over evolutionary history, and interface mapping reveals the physical contacts a protein makes in one genetic background. However, neither can reveal a backup function that becomes visible only when a specific partner is experimentally removed. A paired design can do this, including at interfaces where there was no prior expectation of CENPB involvement. CENPB is unusual among centromeric proteins in being dispensable for viability, but components of the CENP-O/P/Q/U/R complex can also be deleted without substantial loss of mitotic viability in some cell lines (*69, 70*) and would be well suited to the same approach. For the essential CCAN proteins, including CENPC, CENPN, and CENPT, conditional depletion using AID2 or dTAG degrons might offer a route to the same comparison (*71, 72*). More broadly, our simultaneous depletion and complementation strategy addresses the specific challenge of assaying essential genes. However, the paired epiDMS design does not require target-gene essentiality and should extend readily to non-essential proteins using direct mutagenesis and an appropriate phenotypic readout.

epiDMS maps genetic interactions at single-residue resolution and finds dependencies that a single genetic background cannot show. Removing a buffering partner converts a masked dependency into a measurable fitness cost at every residue at once, without prior knowledge of which residues carry it. The buffer is present in wild-type cells but is not in all cell contexts. As noted above, the Y chromosome already lacks centromeric CENPB boxes, so every male somatic cell contains one centromere operating in the condition our CENPB knockout imposes genome-wide. CENPB-box density also varies among alpha-satellite arrays on other centromeres, so buffering capacity differs from chromosome to chromosome within a single nucleus rather than being a uniform property of the cell. CENPB loss does have organismal consequences. Although *Cenpb*-null mice are mitotically and meiotically normal, they show reduced body and testis weights, and null females have substantially smaller uteri and severe age-related reproductive dysfunction whose severity depends on genetic background (*29, 60*). Buffering capacity may therefore vary with tissue, age, and genetic background. The most severe CENPB phenotypes manifest in the germline and reproductive tissues, which we suggested above may shape CENPA constraint and its rapid evolution. Thus, a CENPA variant scored as tolerant in a dividing cell line may not be tolerated in every cell type or at every life stage. Rather than relying on an artificial sensitivity, we propose that epiDMS tests conditions that already occur in patches across chromosomes, tissues, and individuals, but in a more uniform and measurable manner.

DMS analyses often find a high fraction of tolerant residues, and buffering is likely one contributor to observed tolerance. If so, single-background DMS might systematically understate constraint: the apparent robustness of many proteins could be a property of the background in which they were measured. Because a variant’s position on a fitness landscape depends on the cellular or genetic background, a landscape measured in one background sets an upper bound on tolerance rather than a universal one. Mapping those relationships residue by residue is what separates epiDMS from existing interaction screens, which have mapped buffering systematically at the level of whole genes, from yeast synthetic genetic arrays to CRISPR double-knockout libraries in human cells (*73*–*77*). Such screens can establish that two genes interact, but not necessarily reveal which residues carry that interaction, or whether a dependency is distributed across an interface or concentrated at a few contacts. Our results argue for the latter: mutational tolerance at only six CENPA positions was specifically affected by CENPB loss, and these positions fall into two small clusters rather than being broadly distributed across CENPA.

Together, our fitness map and its extension via epiDMS provide both a resource for interpreting CENPA sequence variation and a framework for uncovering the genetic buffering relationships that shape it.

## Data and Code Availability

All data and programming code associated with this manuscript are available at https://github.com/malik-lab-fredhutch/dms-cenpa-2026, including processed scores, tables, and analysis outputs. An interactive browser of the deep mutational scanning scores, in which every variant can be filtered by confidence and mapped onto CENPA structures is available at https://malik-lab-fredhutch.github.io/dms-cenpa-2026. Software environments are distributed as container images at https://github.com/orgs/rasilab/packages.

## Materials and Methods

Plasmids, oligonucleotides, cell lines, and antibodies used in this study are listed in Supplementary Tables S2-S5, and the designed oligonucleotide pool and validation mini-library are listed in Supplementary Tables S6 and S7. DNA sequences of plasmids used in this study are available at https://github.com/malik-lab-fredhutch/dms-cenpa-2026.

### Cell lines and cell culture

Human HEK293T cells engineered to carry a single Bxb1 attP landing pad together with a doxycycline-inducible Cas9 (`hsAS126`, HEK293T) were derived from a previously described serine-recombinase landing-pad system (*34*) and validated in Nugent *et al*. 2025 (*35*). DLD-1 cells in which both endogenous *CENPA* alleles were replaced by gene targeting, one by EGFP-AID-CENPA and the other by CENPA^α2.2^-SNAP-3×HA, in a background stably expressing the auxin-responsive F-box protein OsTIR1-9×Myc (`hsMT030`), were a gift of the Black laboratory (University of Pennsylvania) (*22*). The α2.2 allele carries the substitutions A98C, F101Y, and H104G, which prevent centromere targeting, so that auxin-induced degradation of the EGFP-AID allele removes all centromere-competent CENPA (*22*). HEK293T and DLD-1 cells were cultured in DMEM supplemented with 10% fetal bovine serum (FBS) and 1% penicillin–streptomycin. Cells were passaged with 0.25% trypsin–EDTA and grown at 37 °C in 5% CO_2_. All cell lines tested negative for mycoplasma.

### Plasmid construction

All assemblies were transformed into chemically competent NEB 5-alpha or electrocompetent NEB 10-beta *E. coli*, and constructs were verified by nanopore long-read (Plasmidsaurus) sequencing unless noted otherwise.

#### Complementation donors

Complementation donors are Bxb1 attB plasmids that encode a *CENPA* transgene (wild type or a variant) driven from a doxycycline-inducible promoter, a dual-sgRNA cassette targeting endogenous *CENPA*, and a fluorescent reporter (mCherry or mNeonGreen) that marks integration and provides the readout for competition assays. The parent vectors for this series are the EYFP cassette plasmid `pHPHS806` and the dual-sgRNA reporter plasmids `pHPHS859` (mCherry) and `pHPHS971` (mNeonGreen).

#### Deep mutational scanning sublibraries

The human *CENPA* coding sequence was first recoded with the IDT codon optimization tool, so that it is insensitive to the *CENPA*-targeting gRNAs. Site-saturation oligonucleotide pools (oPools; Integrated DNA Technologies) tile every residue of this recoded sequence, each oligonucleotide carrying one NNK degenerate codon (N, any nucleotide; K, G or T), so all 20 amino acids and a stop codon are represented at every residue. The pools were divided into five sublibraries, each tiling one segment of the coding sequence, and amplified by PCR, while the remaining segments were amplified as wild-type fragments from the recoded template; the 3’-most fragment of each assembly was amplified with a reverse primer that appends a 24-nucleotide (8×VNN) barcode downstream of a constant HA-tag sequence placed after the *CENPA* stop codon, so that the barcode can be read out and the variant region amplified from a fixed priming site. For each sublibrary, the mutagenized amplicon and its wild-type complements were joined by Gibson assembly to KpnI- and AgeI-digested `pHPHS806` and transformed into electrocompetent NEB 10-beta cells, bottlenecked at high colony counts (~10,000 per sublibrary) to preserve barcode complexity. The barcoded *CENPA*-barcode cassettes were then excised with NotI and mixed and matched by Gibson assembly into NotI-digested `pHPHS979`, which supplies the sgCENPA-3 and sgCENPA-4 dual-guide cassette and the mNeonGreen reporter, yielding `pAS149-pAS153`. Oligonucleotide sequences are listed in Supplementary Table S6.

#### sgRNA and barcode reporters for mini-screen

Subpool barcodes were introduced first: a `fluc_6xN_R1` fragment amplified from `pHPHS971` with `oMT262/oMT263` was joined by Gibson assembly to the fragment of EcoRV-digested `pHPHS971`, and five colonies carrying distinct subpool barcodes were kept as `pCB024`. Guide pairs were then assembled into the mCherry vector: `pHPHS859` was digested with BamHI, MluI, and XbaI, and the gel-purified 3981 bp fragment was joined to dual-guide amplicons generated from the tracrRNA template `pHPHS841`, yielding `pCB027` (sgCENPA-3/sgCENPA-4) and the non-targeting control `pCB029` (sgFluc1/sgFluc2). Finally, the same guide pairs were amplified from `pCB027` and `pCB029` with oAS1406/oAS1701 and assembled into NotI, XbaI, and XhoI-digested `pCB024`, yielding the barcoded mNeonGreen reporters `pCB032` and `pCB034`.

#### HA-tagged CENPA donors

These donors carry an N-terminal 3×HA-tagged *CENPA* open reading frame under the doxycycline-inducible promoter together with the sgCENPA-3 and sgCENPA-4 guide pair in the mCherry backbone `pCB027`, so that induction deletes endogenous *CENPA* and expresses the tagged variant at the same time. The wild-type reference `pCB086` was assembled by KpnI insertion of a 3×HA cassette followed by NotI transfer of the tagged open reading frame into `pCB027`. The C-terminal tail variants R130W (`pMT017`), R131W (`pMT018`), and R130W/R131W (`pMT019`) carry the same 3×HA tag and guide pair in the same backbone.

#### Lentiviral constructs for DLD-1 competition

The lentiviral set was built in two steps on the `pLenti_U6_EF1a_mNeonGreen_P2A` backbone `pMT004`. First, BsmBI-digested pMT004 was joined by Gibson assembly to a CRISPRi dual-sgRNA cassette amplified from `pAS414` with `oMT408/oMT409` (targeting *CENPB*) or `oAS2706/oAS2707` (non-targeting control). Second, each of these two backbones was digested with MluI and assembled with a barcoded *CENPA* fragment amplified from synthetic gene fragments (Twist Bioscience) with `oMT410/oMT411`, giving the eight constructs `pMT027-pMT034` in a 2 × 4 design of sgRNA {non-targeting, *CENPB*} × CENPA {wild type, R130W, R131W, R130W/R131W}, each carrying a set of unique barcodes.

#### CENPB dual-sgRNA plasmid

A dual-sgRNA cassette targeting two sites in *CENPB* was amplified from `pHPHS841` with `oMT327/oMT328` and assembled by Gibson assembly into the gel-purified 3981 bp fragment of BamHI, XhoI, and MluI-digested `pHPHS859`, yielding `pCB105`.

### Integration into landing pad

Landing-pad cells were seeded one day prior to transfection and transfected at ~90% confluency with attB donor and Bxb1 recombinase donor (`pHPHS115`, a gift from Orion Weiner, Addgene plasmid #119901) (*78*) at a 4:1 mass ratio using Lipofectamine 3000 with P3000 reagent (representative 6-well scale: 1.6 µg donor + 0.4 µg recombinase). Beginning ~3 days post-transfection, integrants were selected with puromycin (2 µg/mL) for 5–6 days; the EF1α-driven puromycin marker reports successful integration. Transgene and Cas9 expression were induced with doxycycline (2 µg/mL final; from a 20 mg/mL stock). For competition assays, wild-type and variant donors were co-integrated as mCherry (wild type) and mNeonGreen (variant/stop) reporters, giving an initial mixed population that was tracked over time.

### Flow cytometry

After dissociating cells from culture dishes, they were pelleted and resuspended in Dulbecco’s phosphate-buffered saline (Gibco 14190-144) supplemented with 5% FBS. Forward scatter (FSC), side scatter (SSC), BFP fluorescence (BV421), YFP fluorescence (FITC), and mCherry fluorescence (PE.Texas.Red) were measured for 10,000 cells in each sample using a BD FACS Symphony or Fortessa instrument. A cell was called positive in a channel when its signal in that channel exceeded the top 0.1% of the untransfected parental line measured in the same run, which sets the background gate separately for each channel. For the pairwise competition assays, the percentages of mCherry-positive and mNeonGreen-positive cells were recorded at each timepoint after doxycycline induction, and relative fitness was summarized as the ratio of the two percentages normalized to the first timepoint.

### DMS library barcode–variant linkage

To assign barcodes to variants, plasmid libraries were sequenced by paired-end Illumina sequencing and analyzed with a custom `Snakemake` (*79*) workflow. The 24-nucleotide barcode and the variant insert were extracted from defined read positions, and each read’s insert was aligned back to the wild-type *CENPA* reference by self-alignment with `Bowtie2` (*80*) (v2.4.5; parameters `-L 19 -N 1 --all --norc --no-unal`) and processed with `SAMtools` (*81*). Mismatches relative to the wild-type sequence were called with `Biopython` (*82*) to identify the codon and amino-acid substitution at each position. Barcodes were retained if they carried a minimum of five supporting reads, producing a barcode-to-variant lookup table.

### DMS selection and sequencing

Landing-pad cells carrying the integrated DMS library were induced with doxycycline on day 0 to express Cas9 (deleting endogenous *CENPA*) and the barcoded transgenic variants, and cells were passaged approximately every two days, carrying approximately 4 × 10^6^ cells into each of two 15-cm dishes at every passage, which is approximately 1,800 cells per codon variant in the library. Total RNA was harvested every 2 days from day 2 to day 20, one ten-point time course per genetic background. RNA was extracted with TRIzol followed by the Zymo Direct-zol RNA Miniprep kit; polyadenylated mRNA was enriched on oligo-dT_25_ beads (NEB S1419S) and reverse-transcribed with SuperScript IV using a barcode-capturing primer. Barcodes were amplified in indexed amplicon PCRs with Q5 High-Fidelity polymerase (20 cycles for cDNA) and sequenced on an Illumina NextSeq 2000 (single-end, with dedicated index reads), targeting ≥25–50 million reads per sample.

### DMS fitness scoring

The 24-nucleotide barcode and a 7-nucleotide UMI were extracted from fixed read positions, and reads whose barcode carried an ambiguous base were discarded. Each distinct barcode-UMI combination was counted once, whatever its read depth. Barcodes were restricted to those in the linkage table, and the count of an amino acid variant is the sum of its distinct UMIs across its barcodes, pooling synonymous codons. No minimum barcode count or per-variant count was applied. The fitness scores reported throughout the manuscript were computed with `Rosace` (*41*) (container `rosace-jupyter:0.1.1; cmdstanr`). Per-variant count matrices were assembled for each background with `CreateAssayObject (type = “growth”, rep = 1`), filtered (`FilterData, na.rmax` = 0.5), imputed by k-nearest-neighbours (`ImputeData, impute.method = “knn”`), total-count normalized (`NormalizeData, normalization.method = “total”`), and integrated with `IntegrateData`. This yielded scores for 2,610 missense variants in the wild-type background and 2,607 in the knockout, where `FilterData` dropped F84Y, R72Y and R8N for missing data. Each background was scored from one such time course, so the scores carry no between-replicate variance. `RunRosace` was run with position as the grouping variable (`pos.col = “position”`), synonymous/negative-control variants as the neutral reference (`ctrl.col = “type”, ctrl.name = “sense”`), and nonsense variants as the loss-of-function anchor (`stop.col = “type”`, stop.name = “nonsense”). Per-variant and per-position scores were exported with `OutputScore (sig.test = 0.05`). Throughout, variants were classified as negative (Neg), positive (Pos), or neutral from the `Rosace label` column, which is derived from the `test.neg` and `test.pos` posterior tests, rather than from the raw local false sign rates in the same table. The mutational tolerance of a position, φ, is the position-level effect that `Rosace` estimates when variants are grouped by position, taken as the posterior mean `phi_mean`, on the scale in which synonymous variants define neutrality. It is a shrunk estimate that agrees closely with the arithmetic mean of the variant scores at that position (Pearson *r* = 0.99). Δφ denotes the corresponding per-position quantity compared between genetic backgrounds, defined below.

### Mapping scores to structure

Per-position fitness scores and derived attributes were mapped onto the human CENPA nucleosome structure (PDB `7PII`; CENPA chains A/E) using `ChimeraX` command scripts (`.cxc`) and ChimeraX per-residue attribute files (`.defattr`). Additional structures were mapped analogously (`3R45`, the CENPA–H4–HJURP complex; `6BUZ`, the CENPA nucleosome bound to CENPN; and `6MUP`, bound to both CENPC and CENPN). Interface residue sets used to summarize constraints at CENPA’s binding partners (histone H4, HJURP, CENPC, CENPN) were derived from PDBe-KB interaction annotations for UniProt P49450, which are the sets plotted in the interface track of the mutational landscape; direct atomic contacts between chains were additionally computed with `Biopython` (`NeighborSearch`, 5 Å distance threshold) on `3R45, 6MUP` and `7PII`.

### Generation of a CENPB knockout cell line

A CENPB knockout derivative of the `hsAS126` landing-pad line was generated by transiently transfecting the dual-sgRNA plasmid `pCB105` into doxycycline-induced `hsAS126` cells to express Cas9. Single-cell clones were isolated by limiting dilution (~0.5 cells/well) into 96-well plates and expanded.

The targeted *CENPB* locus was PCR-amplified across both guide-RNA cut sites from clonal genomic DNA, and individual alleles were resolved by TA cloning (NEB PCR Cloning Kit) followed by Sanger sequencing of multiple colonies per clone, with nanopore sequencing (Plasmidsaurus) used to resolve ambiguous Sanger traces; clones carrying amplicons inconsistent with on-target *CENPB* sequence were excluded from further characterization. Five clones carrying frameshift or premature-stop alleles confirmed across multiple sequenced colonies (`hsMT068–hsMT072`) were assessed for loss of centromeric CENPB by immunofluorescence relative to parental `hsAS126` cells, then pooled in equal cell numbers to generate a polyclonal CENPB knockout line (`hsMT073`) used for all downstream CENPB knockout experiments, mitigating potential clone-specific effects.

### CENPB knockout DMS and delta scores

To measure how loss of CENPB alters CENPA constraints, the complete DMS selection was repeated in a CENPB knockout background (`hsMT073`) alongside the wild-type background (`hsAS126`). The per-position epistasis score is obtained by extending `Rosace` to infer jointly the variant effects shared between backgrounds and the variant effects that differ between them, which are the epistatic effects. A position-level normal prior is placed on the per-variant differential effects, and the position-level mean is denoted Δφ. A modified regularized horseshoe (*83*) is placed on the position-level mean to encourage sparsity, and significance is called by local false sign rate below 0.05. A negative Δφ therefore marks a position whose substitutions become more deleterious when CENPB is absent. The model was fit in `Stan` (`RStan` 2.36.0) with the default NUTS sampler, 4 chains, and 1000 warmup and 1000 sampling iterations per chain; no divergent transitions were observed.

### Dominant-negative analysis

Dominant-negative (DN) variants were defined from the wild-type-background scores as Neg missense variants lying significantly below the deleterious mode of the truncation distribution. Truncations fall into two classes by position: those outside residues 118–132 behave as clean null alleles (*n* = 121, median −0.96), whereas those within the β-strand and α3 helix are substantially more deleterious (*n* = 15, median −3.87, MAD 1.21). The threshold was set one median absolute deviation below the centre of this second class (−3.865 − 1.207 = −5.072), placing it below 87% (13/15) of those truncations. A variant was called DN when its one-sided upper 95% bound (mean + 1.645 × SD) fell below this threshold, yielding 19 variants at 13 positions.

### Follow-up mini-screen

A pooled secondary screen of individually designed *CENPA* inserts was used to reproduce DMS scores with a construct design independent of the DMS library. Each insert is a full-length *CENPA* coding sequence, recoded with the IDT codon optimization tool, carrying a defined substitution and a 6-nucleotide insert identifier placed between two halves of a nanoluciferase spacer, ordered as a synthetic gene fragment (Twist Bioscience). The inserts reported here are 22 single substitutions spanning DMS scores from strongly deleterious to mildly favored, including the dominant-negative candidates called above and the neutral controls, together with the wild-type *CENPA* reference and three stop-codon controls (G2*/P3*/R4*, S37*, and L105*). Their sequences, identifiers, and insert names are listed in Supplementary Table S7.

The gene-fragment pool was cloned by Gibson assembly into a landing-pad acceptor and transferred into the barcoded dual-sgRNA reporters `pCB032` and `pCB034` described under Plasmid construction, giving the two subpools `pCB048` and `pCB050`. These pair the same pooled inserts with sgCENPA-3/sgCENPA-4, which deletes endogenous *CENPA*, and with the non-targeting pair sgFluc1/sgFluc2, so that insert fitness is read out in the absence and presence of endogenous *CENPA* within one pooled culture, and were integrated into the `hsAS126` landing pad at a transfection coverage of at least 3× the library complexity, then selected and induced as described under Integration into landing pad.

Total RNA was harvested on days 2, 4, 7, 15, 17, and 19 post-doxycycline induction, then extracted, enriched for polyadenylated mRNA, reverse-transcribed, and amplified as indexed barcode amplicons as described under DMS selection and sequencing. Libraries were sequenced on an Illumina NextSeq 2000 (P3, 40 × 7 × 0 × 6 cycles). The 6-nucleotide insert identifier, the 6-nucleotide subpool barcode, the 6-nucleotide reporter barcode, and the 7-nucleotide UMI were extracted from their fixed read positions, and molecules were deduplicated on the UMI within each identifier, subpool, and barcode combination. Insert identifiers were matched exactly and additionally at Hamming distance 1 to recover inserts with low counts. Log_2_ fold changes were computed in R per reporter barcode after counts-per-million normalization within each subpool and timepoint, relative to the day-2 timepoint, and summarized per insert and subpool. Fold changes at day 19 were compared with the human wild-type insert of the same subpool by two-sided Welch *t*-test, corrected across inserts within each subpool by the Benjamini–Hochberg procedure. Mini-screen fold changes were correlated with the Rosace DMS scores by Pearson correlation.

### DLD-1 CRISPRi cell line

The CRISPRi-competent derivative `hsMT084` was generated from `hsMT030` by lentiviral transduction with `pHR-UCOE-SFFV-Zim3-dCas9-P2A-BFP` (`pAS1014`, a gift from Marco Jost and Jonathan Weissman, Addgene plasmid #188767) (*84*). Cells were seeded at 30,000–50,000 per well in 12-well plates and transduced in medium containing 8 µg/mL polybrene by spinfection at 500 rpm for 30 min at room temperature, with a medium change the following morning. The transduced population was sorted on a BD FACSymphony S6 for the top 50% of BFP signal within the BFP-positive gate. Cells were resuspended in PBS with 4% FBS for sorting, collected into DMEM with 20% FBS, then expanded and frozen as a polyclonal stock.

### DLD-1 competition assays

Competition assays were performed in `hsMT084`, which carries an auxin-inducible degron of endogenous CENPA together with the CRISPRi machinery described above. The eight lentiviral constructs `pMT027–pMT034` described under Plasmid construction were transduced individually, and each transduced population was sorted on a Sony MA900 for the lowest 10% of mNeonGreen signal within the BFP-positive, mNeonGreen-positive gate, selecting for low-copy integrants. Sorted populations were expanded, pooled, and competed with or without auxin-induced degradation of endogenous CENPA. CRISPRi knockdown of *CENPB* was confirmed by Plasmidsaurus RNA sequencing of cells transduced with `pMT031` and `pMT027`, one sample per sgRNA, quantified as gene-level counts per million from the Plasmidsaurus expression matrix.

Genomic DNA was collected on days 0, 2, and 4 from four biological replicates. Each replicate was an independent culture split from the pooled population at day 0, which is the shared baseline. The barcoded amplicon was sequenced on an Illumina NovaSeq. Reads were demultiplexed on a 6-nucleotide inline index and the 12-nucleotide construct barcode was extracted from its fixed read position and matched exactly against a whitelist built from an independent long-read linkage table. Per-construct log_2_ fold changes were computed relative to each replicate’s own day-0 baseline, and the CENPB dependence of each variant was defined as log_2_FC(*CENPB* sgRNA) − log_2_FC(non-targeting sgRNA). The sgRNA × variant interaction was tested within replicates as the difference in CENPB dependence between each mutant and wild type, by paired *t*-test across the four replicates with Holm correction over the three mutants within each day and auxin condition.

### Immunofluorescence microscopy

Cells were seeded on poly-L-lysine-coated (Sigma P4832) glass-bottom dishes or plates (MatTek), fixed in 4% paraformaldehyde in PBS (with Ca^2+^/Mg^2+^) for 10–15 min at room temperature, permeabilized in 0.05% Triton X-100 for 5 min, and blocked in 10% BSA for 30 min–1 h. CENPA and CENPB were detected in two sequential rounds, each with its primary antibody diluted in 5% BSA and incubated overnight at 4 °C followed by an Alexa Fluor-conjugated secondary antibody (Invitrogen, 1:1000) for 45 min–1 h at room temperature: first mouse anti-CENPA (1:200; GeneTex GTX13939) with goat anti-mouse Alexa Fluor 488, then rabbit anti-CENPB (1:200; Abcam ab25734) with goat anti-rabbit Alexa Fluor 633. DNA was stained with Hoechst (1:1000, 10 min) or mounted in DAPI-containing SlowFade Gold. Images were acquired on a Leica Stellaris Falcon confocal microscope (Leica DMI8) with a 63× oil-immersion objective at 3× zoom and 1024 × 1024 resolution, as z-stacks at 0.3 µm step size with laser intensities held constant across cell lines (405/Hoechst, 488 and 633 nm channels).

### Micronuclei scoring

Micronuclei were scored 10 days after doxycycline induction of Cas9 and the transgene, in landing-pad cells carrying 3×HA-tagged wild-type *CENPA* or the R130W, R131W, or R130W/R131W variant in the wild-type (`hsMT086, hsMT088-hsMT090`) and CENPB knockout (`hsMT091, hsMT093-hsMT095`) backgrounds. Micronuclei were scored from ImageXpress Micro DAPI images (40×, 1024 × 1024, 16 fields per well) using a semi-automated pipeline: nuclei were segmented and counted in `Python` with a pretrained `StarDist` (*85*) model (`2D_versatile_fluo`), and micronuclei were counted manually in Fiji using the Multi-point tool. Micronuclei were scored by standard criteria (*86*) (DAPI-positive bodies separate from but of similar intensity to the main nucleus, ~1/16–1/3 of the nuclear diameter, rounded, and not connected by a chromatin bridge), excluding mitotic figures, apoptotic blebs, and debris; low-confluency fields (fewer than five nuclei) were excluded.

### Immunoblotting

Cells were lysed in buffer A (a gift from the Biggins laboratory) supplemented with benzonase, quantified by BCA assay, normalized, and resolved on 12% SDS-PAGE gels (~15 µg per lane) at 120 V for ~1 h before transfer to nitrocellulose (Bio-Rad Trans-Blot Turbo). Membranes were blocked in LI-COR TBS blocking buffer, probed with primary antibodies overnight at 4 °C, incubated with donkey anti-rabbit IRDye 800CW secondary antibody (1:10,000) for 1 h at room temperature, and imaged on a LI-COR imager.

To confirm deletion of endogenous CENPA, lysates were collected 10 days after doxycycline induction from parental `hsAS126` cells and from landing-pad cells expressing 3×HA-tagged wild-type *CENPA* (`hsMT040`) or the triple-stop control (`hsMT041`). The membrane was cut after transfer and probed with rabbit anti-CENPA (1:1000; Abcam ab45659) on the lower piece and rabbit anti-β-actin (1:3000) on the upper piece, then stripped and reprobed with rabbit anti-α-tubulin (1:1000) as a second loading control. Anti-CENPA detects the endogenous and the transgenic protein alike, so the parental and transgene-expressing lanes together report the loss of the endogenous protein.

To confirm loss of CENPB in the knockout pool, lysates of parental `hsAS126` cells and of the polyclonal knockout pool `hsMT073` were resolved as above and probed with rabbit anti-CENPB (1:1000; Abcam ab25734) and rabbit anti-GAPDH (1:10,000) as a loading control. After transfer this membrane was cut at ~35 kDa and the two pieces were probed separately.

### Sequence conservation

Per-residue conservation was summarized as Shannon entropy (H = −Σ p_i_ log_2_ p_i_) over the `TOGA` (*87*) codon alignment of human *CENPA* (transcript `ENST00000335756`) after filtering, with species named from the Zoonomia placental mammal assembly list (*45*). Of its 573 sequences, 361 began with ATG and were unique; these were translated, degapped against the human sequence, and reduced to 93 placental sequences at 90% identity with the redundancy-reduction tool of the `MAFFT` (*88*) web server. Shannon entropy was computed per alignment column over every character present, so alignment gaps and ambiguous residues count as distinct symbols and contribute to the entropy alongside amino acid substitutions. Entropy was compared per position with the DMS position scores, and positions were additionally marked by whether the human CENPA residue is identical to the aligned residue of human histone H3.1.

### Comparison with yeast alanine scans

UniProt sequences P49450 (human CENPA), P68431 (human H3.1), P61830 (yeast H3), and P36012 (yeast CENPA^Cse4^) were aligned to human CENPA by global pairwise alignment with BLOSUM62. Forty-four residues are identical in all four; the initiator methionine is excluded, since it is absent from the mature protein and has no DMS score. Each residue was marked essential or not from two published alanine scans, the *CSE4* scan of Camahort et al. (*47*) and the SHIMA core-histone library of Nakanishi et al. (*46*). We used the original essential calls (inviability of the alanine substitution) without recomputing them. Nakanishi positions are mature numbering, which was checked against the yeast H3 sequence. Five of the 44 are alanine in all four proteins (A90, A93, A100, A116, A129), so neither scan could test them. Supplementary Table S1 lists the per-residue mutational tolerance and DMS class.

### Human population and cancer variants

Population variants were taken from gnomAD v4.1.2 (*89*), transcript `ENST00000335756.9`, VEP missense annotations only, with no frequency filter; 158 carry a fitness score. Somatic mutations were retrieved from the cBioPortal API (*90*–*92*), every *CENPA* call across all 546 mutation profiles (132 missense single mutations). Mutation frequency per tumor was computed in the TCGA PanCancer Atlas (*93*) alone, the 32 `_tcga_pan_can_atlas_2018` studies covering 10,443 whole-exome tumors, for which every tumor was sequenced for every gene and the studies do not share patients. Frequencies are missense-mutated tumors per 100 codons, using UniProt lengths. *CENPA* is compared with the single-copy H3 variant genes `H3-3A, H3-3B, H3-4`, and `H3-5`, all within five residues of its length; the clustered histone genes are excluded because each family spans 13 to 19 near-identical paralogs. Observed variants were compared with the missense variants seen in neither cohort by two-sided Mann-Whitney U test.

### CENPA against H3 substitutions

Human CENPA (P49450) and histone H3.1 (P68431) were aligned with `Clustal Omega` (*94*) (v1.2.4) and columns gapped relative to CENPA were removed. Within the histone fold domain, residues 43 to 135, 37 positions differ. At each, the substitution to the aligned H3 residue was called significantly deleterious when its `Rosace` label was Neg; seven qualified. Those seven were split by the per-position label: a position that is itself Neg rejects most substitutions and is called broadly intolerant, and the rest reject the H3 residue in particular and are called tolerant. The sequence logo was drawn with `dms2_logoplot` of `dms_tools2` (*95*) (v2.6), which uses a modified `WebLogo` (*96*): each letter is one substitution and its height that substitution’s `Rosace` score, so a stack is the summed score at that site, and only substitutions with a significant score are drawn.

### Structural predictions

Changes in folding stability (ΔΔG) of the CENPA–H4 heterodimer were predicted for all CENPA missense variants with `ThermoMPNN` (*52*), on CENPA (chain A) and histone H4 (chain B) of the CENPA–H4–HJURP crystal structure (`3R45`) (*54*) and the CENPA nucleosome cryo-EM structure (`7PII`) (*53*). Per-variant ΔΔG was averaged over the structures covering each position (7PII, residues 41–139; `3R45`, residues 59–140), and variants with ΔΔG > 1.0 kcal/mol were considered destabilizing. Relative solvent accessibility (RSA) of CENPA residues was computed on the histone octamer (chains A–H) of five CENPA nucleosome structures (`3AN2, 6BUZ, 6MUP, 6O1D, 7PII`) with the Shrake–Rupley algorithm (*97*) in `Biopython` (*82*), normalized to theoretical maximum accessible surface areas (*98*), and averaged over the structures covering each position; residues with RSA ≤ 0.2 were considered buried. DNA, CENPC and CENPN chains were excluded, so burial reflects occlusion by the nucleosome itself, and the first and last modelled residue of each structure was discarded. Fitness of variants at buried and exposed positions was compared with a two-sided Wilcoxon rank-sum test, and correlations with fitness were computed as Spearman’s ρ.

## Acknowledgements

This research was funded by the HHMI Hanna H. Gray Fellowship GT16007 (M.T.M, H.P), NIH R35 GM119835 (A.R.S.), NIH R35 GM160065 (A.X, J.R, and H.P), NSF MCB 1846521 (A.R.S.), NIH R01 AT012826 (A.R.S.), with support from NIH P30CA015704 of the Fred Hutch/University of Washington/Seattle Children’s Cancer Consortium, which includes the Genomics & Bioinformatics (RRID:SCR_022606) shared resources. H.S.M. is an investigator of the Howard Hughes Medical Institute. The funders played no role in study design, data collection, interpretation, or preparation of this manuscript.

