## Supplementary Figures for "Deep Mutational Scans Reveal Intrinsic and Epistatic Constraints on Human CENPA"

[†] Correspondence: Maria Toro Moreno, 1100 Fairview Avenue N., A2-025, Seattle, WA 98109; mtoromor@fredhutch.org


---

#### Supplementary Figures


**Figure S1.** Complemented CENPA expression, library quality control and screen reproducibility.

**Figure S2.** Identification of putative dominant-negative variants.

**Figure S3.** CENPA missense variants in the human population and in cancer genomes.

**Figure S4.** Identification of recognition-specific constraints.

**Figure S5.** Burial and predicted stability against DMS fitness.

**Figure S6.** Evidence behind the CENPA interaction network and the cluster 1 environment.

**Figure S7.** Validation of the polyclonal CENPB knockout line and of CENPB knockdown by CRISPRi.

**Figure S8.** Fitness landscape of CENPA in the absence of CENPB.

### Supplementary Figures

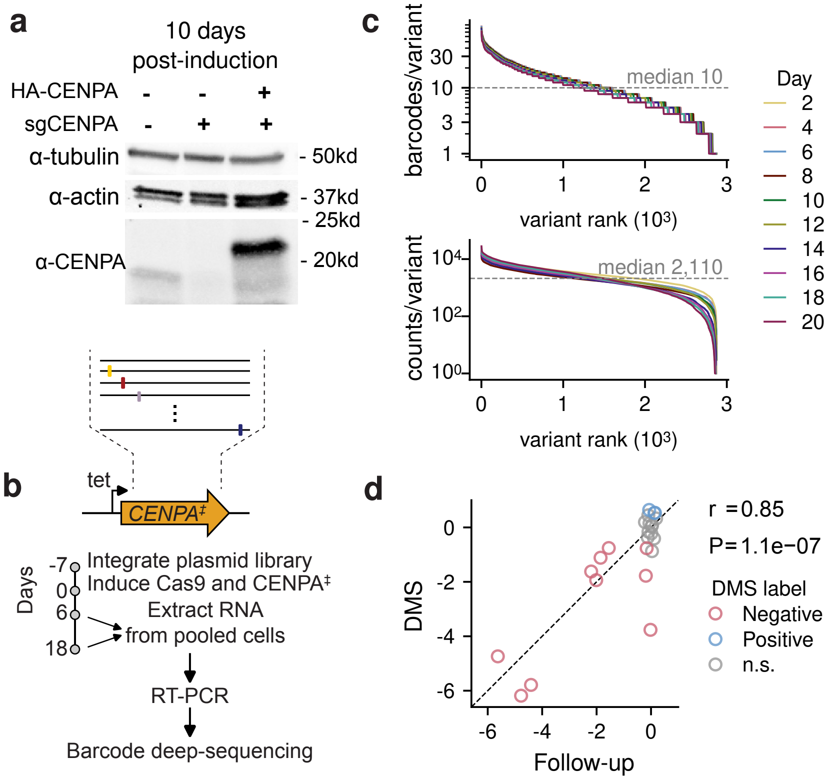


**Figure S1. Complemented CENPA expression, library quality control and screen reproducibility.**
**a.** Western blot of whole-cell lysate 10 days after induction, probed with anti-CENPA, anti-actin and anti-tubulin, comparing HA-tagged complementing $CENPA^{‡}$ with endogenous CENPA in cells carrying sgCENPA. The HA tag is carried by the donors used for this blot but the DMS library was cloned without it. **b.** Cloning of the barcoded DMS library and the screen timeline: plasmid library integration, induction of Cas9 and $CENPA^{‡}$, RNA extraction from the pooled cells, RT-PCR, and barcode deep sequencing over 20 days. **c.** Library statistics per amino acid variant across 2,874 variants: barcodes per variant (median 10) above counts per variant (median 2,110), each plotted against variant rank, with one curve per sequencing day from day 2 to day 20. Counts are distinct UMIs summed over a variant's barcodes. **d.** Fitness estimates from the pooled DMS against the follow-up mini-screen for the variants shared between them (Pearson $r = 0.85$, $P = 1.1 \times 10^{-7}$). Variants with no called effect are labeled as n.s. Of the 10 variants scored as deleterious in the DMS, 7 were significantly depleted in the follow-up screen (Benjamini–Hochberg adjusted $P < 0.05$), as were 2 of the 3 scored as beneficial; all 11 neutral variants changed by less than 0.25 $\log_2$ units.

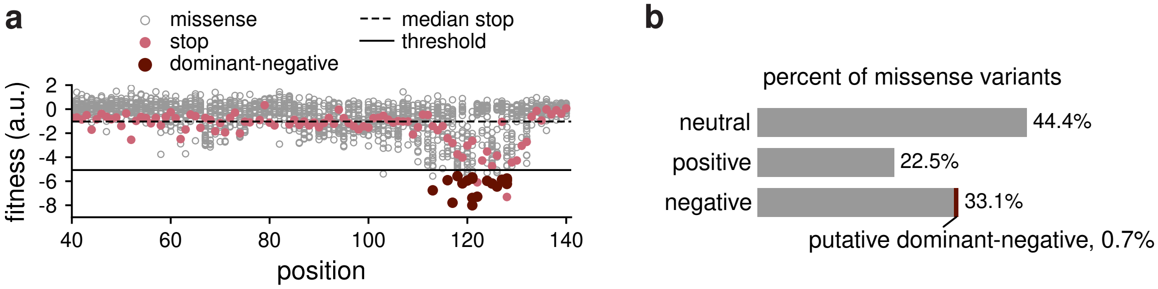


**Figure S2. Identification of putative dominant-negative variants.**
**a.** Fitness of every missense and stop variant along CENPA, with the median stop score and the dominant-negative threshold marked. The 19 variants that fall below the threshold are shown in dark red. **b.** Percent of the 2,610 missense variants classified as neutral (44.4%), positive (22.5%) or negative (33.1%). The dark segment of the negative bar is the 19 putative dominant-negative variants, 0.7% of all missense variants and 2.2% of the negative class.

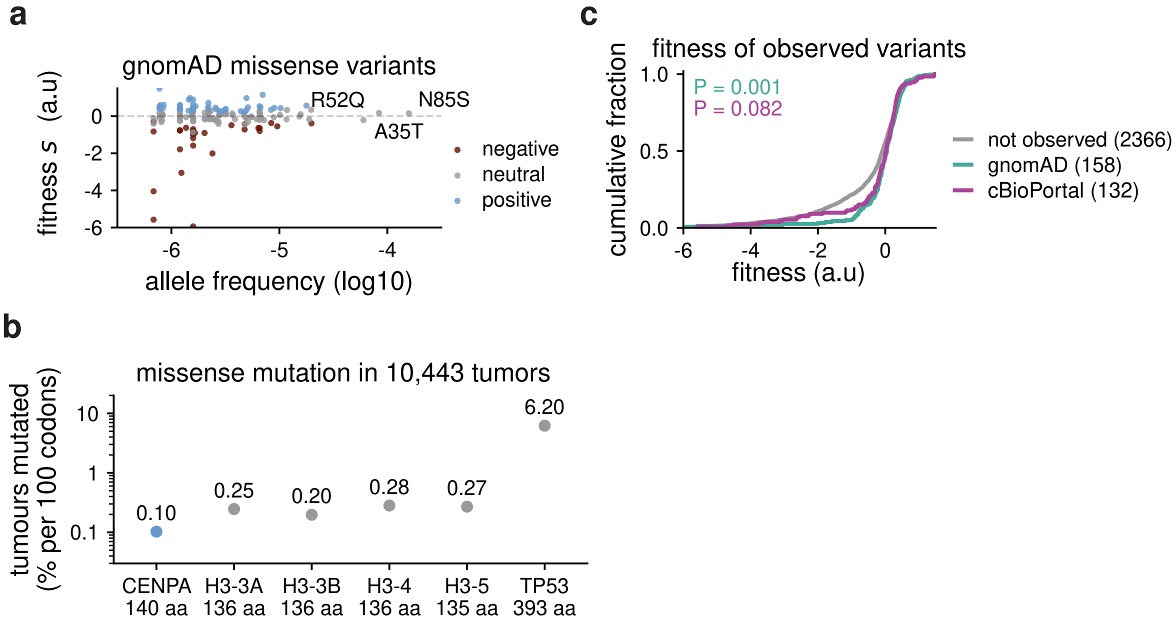



**Figure S3. CENPA missense variants in the human population and in cancer genomes.**
**a.** DMS fitness against allele frequency for the 158 scored CENPA missense variants in gnomAD, colored by fitness class. The three most common are labeled. **b.** Missense mutations per tumor per 100 codons in the TCGA PanCancer Atlas, for CENPA, the four H3 variant genes and TP53. Coding lengths are given below each gene. **c.** Cumulative distribution of DMS fitness for variants observed in gnomAD or in cancer genomes, against the 2,366 missense variants recorded in neither cohort. The 132 scored cancer variants are drawn from all studies in cBioPortal. $P$ values are two-sided Mann–Whitney against the not-observed set.

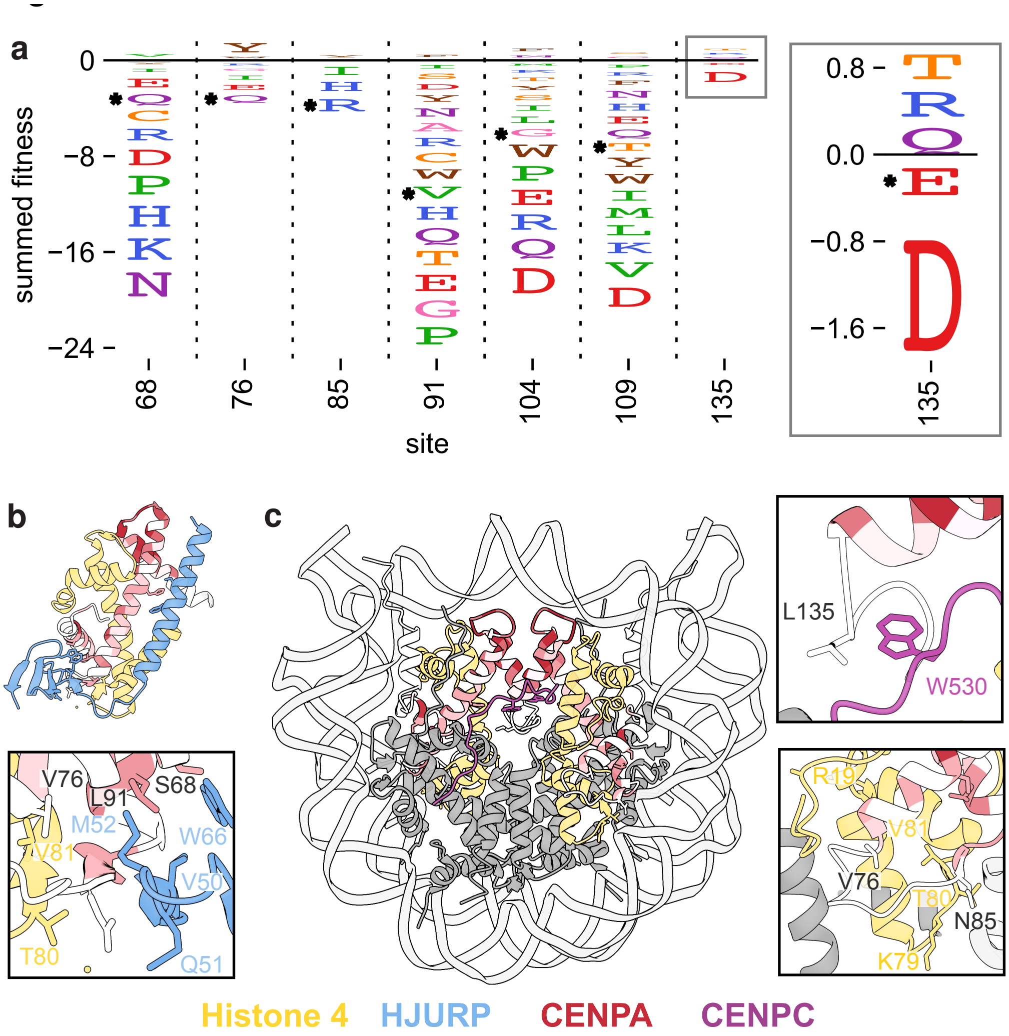


**Figure S4. Identification of recognition-specific constraints.**
**a.** Summed fitness of all missense substitutions at the seven CENPA positions that are significantly deleterious when mutated to the H3 residue, of the 37 positions that differ between CENPA and H3 in the histone-fold domain. Letter height is the summed fitness and asterisks mark the H3 residue at each position. The inset enlarges site 135. **b.** CENPA-H4-HJURP complex (PDB 3r45), with CENPA colored by mutational tolerance ($\varphi$) from white to red, saturating at $-2$. **c.** CENPA nucleosome (PDB 6mup), colored as in above.

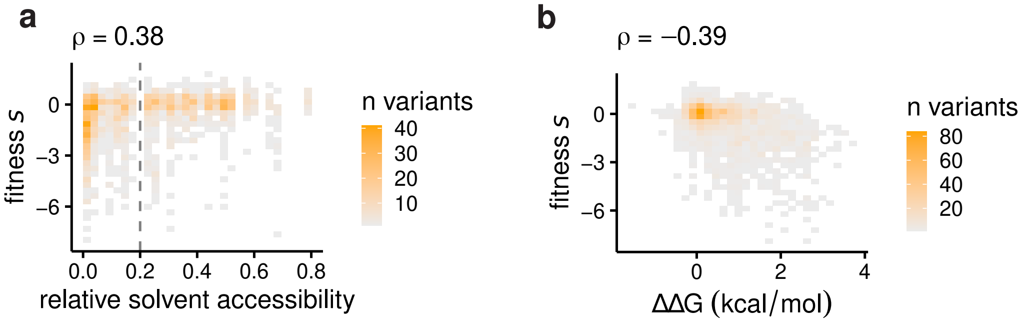


**Figure S5. Burial and predicted stability against DMS fitness.**
**a.** DMS fitness of every missense variant against the relative solvent accessibility of its position in the histone octamer, averaged over five CENPA nucleosome structures. The dashed line is the buried/exposed cutoff of 0.2. **b.** DMS fitness against the predicted change in folding stability ($\Delta\Delta G$) of the CENPA-H4 heterodimer, computed with ThermoMPNN using both chains of PDB 7PII and 3R45 ($\rho = -0.39$). Both panels are two-dimensional bins shaded by the number of variants.

**a**

| interaction | evidence | reference |
| --- | --- | --- |
| CENPA-H4 | structural | Sekulic et al. 2010 |
| CENPA-H2A, H2B and CEN DNA | structural | Tachiwana et al. 2011 |
| CENPA-CENPC | structural | Kato et al. 2013; Ali-Ahmad et al. 2019 |
| CENPA-CENPN | structural | Carroll et al. 2009; Pentakota et al. 2017 |
| CENPC and CENPN on one nucleosome | structural | Yatskevich et al. 2022 |
| CENPA-CENPB | biochemical | Fujita et al. 2015 |
| CENPB-CEN DNA | biochemical | Tanaka et al. 2005 |
| CENPB-CENPC | biochemical | Fachinetti et al. 2015 |

**b**

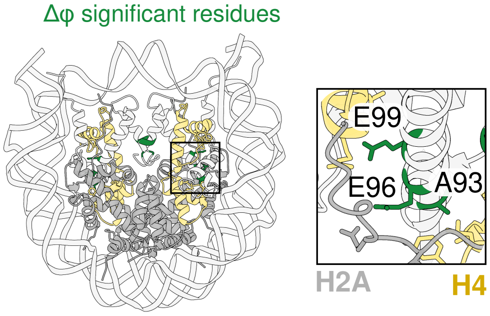


**Figure S6. Evidence behind the CENPA interaction network and the cluster 1 environment.**
**a.** Key references for each edge of the CENPA interaction network drawn in **Figure 4a**, grouped by evidence class. Structural evidence is a structure of the two proteins together (*1–7*), and biochemical evidence is a reconstituted or cellular interaction without such a structure (*8–10*). **b.** The cluster 1 residues A93, E96 and E99 in the CENPA nucleosome (PDB 6mup), with side chains shown for them and for every residue of another chain within 5 Å. The six positions with a significant negative $\Delta\varphi$ are green, as in **Figure 4c**; cluster 2 carries no side chains in this view. H4 is tan, and H2A and H2B are gray.

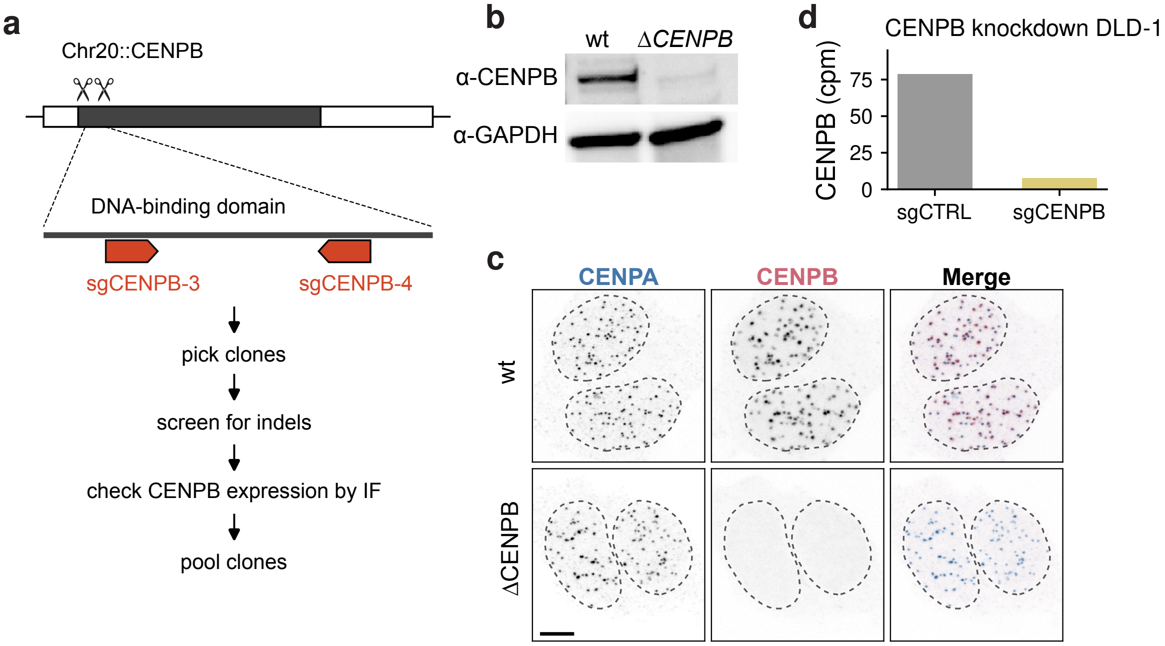


**Figure S7. Validation of the polyclonal CENPB knockout line and of CENPB knockdown by CRISPRi.**
**a.** CRISPR strategy for the CENPB knockout. **b.** Western blot of whole-cell lysate from parental (wt) and the polyclonal CENPB knockout pool (Δ*CENPB*), probed with anti-CENPB and anti-GAPDH. The membrane was cut at ~35 kDa after transfer and the two pieces probed separately. **c.** Immunofluorescence of CENPA (Alexa 488) and CENPB (Alexa 633) in parental (wt) cells and in the polyclonal CENPB knockout pool. Maximum-intensity projections over Z; display limits are fixed per channel across both rows. Nuclei are outlined with dashed contours traced on the Hoechst channel. Scale bar, 5 µm. **d.** CENPB expression in DLD-1 CRISPRi cells transduced with a non-targeting (sgCTRL) or a *CENPB*-targeting (sgCENPB) dual-sgRNA construct, each carrying wild-type CENPA, measured by Plasmidsaurus RNA sequencing.

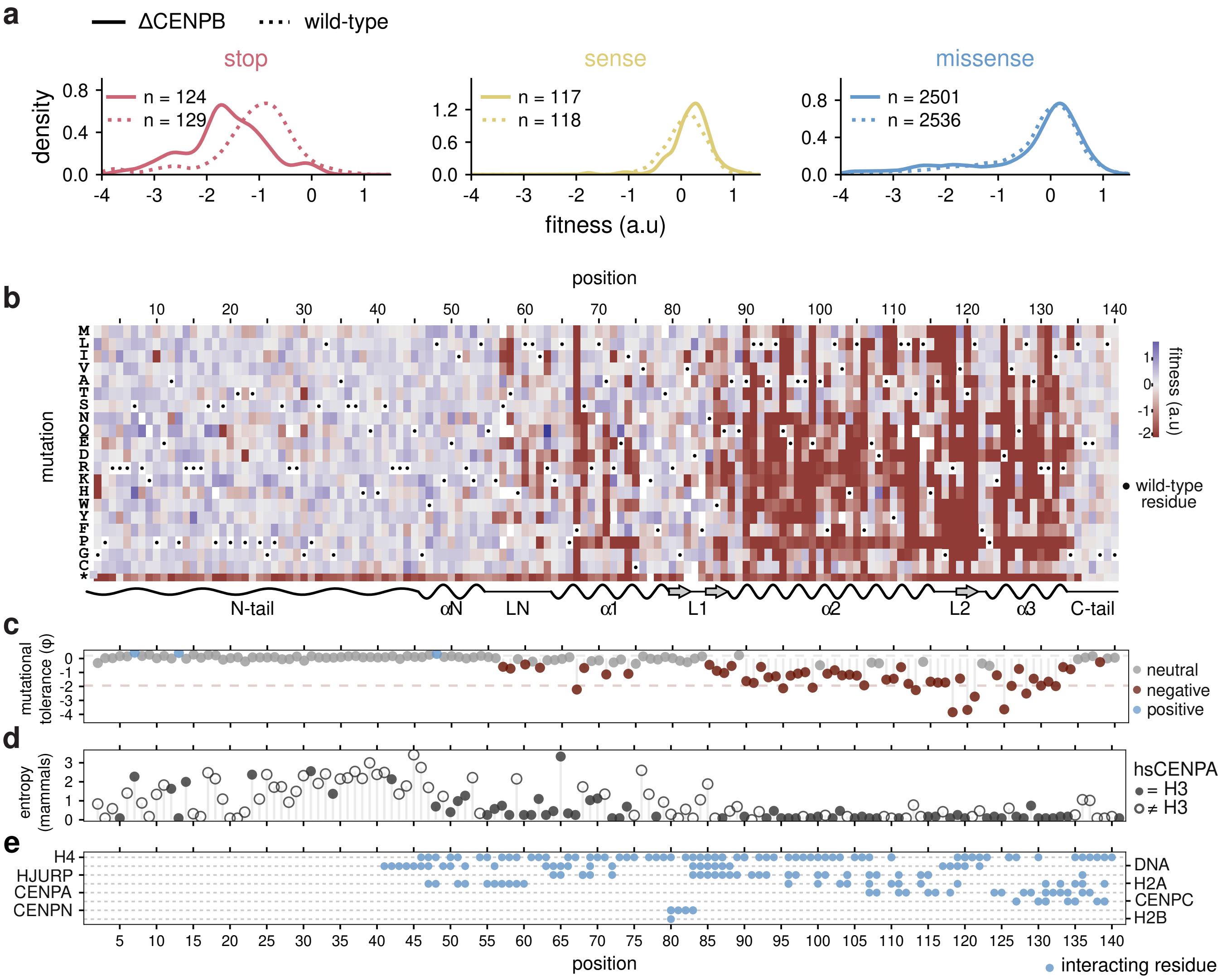


**Figure S8. Fitness landscape of CENPA in the absence of CENPB.**
**a.** Distribution of Rosace fitness scores for stop, synonymous and missense variants, one plot per class, in the CENPB-knockout background (solid) and in the wild-type background (dotted). The number of variants drawn is given beside each curve. **b.** Heatmap of Rosace fitness scores of all variants tested in the CENPB-knockout background, drawn as in **Figure 2a**. Empty cells were not tested, and dots indicate the wild-type residue. The secondary-structure cartoon below shows the CENPA elements. **c.** Site-level mutational tolerance ($\varphi$), colored by Rosace classification as neutral, negative or positive. **d.** Shannon entropy per position across an alignment of 93 placental mammal CENPA sequences, spanning ~100 million years of evolution and redundancy-reduced at 90% identity. Filled circles indicate positions where the human CENPA residue is identical to human H3, open circles where it differs. **e.** CENPA positions at the interface with each partner (H4, HJURP, CENPA itself across the nucleosome dyad, CENPN, DNA, H2A, CENPC, H2B), from PDBe-KB annotations for UniProt P49450.
